# Longitudinal scRNAseq-derived tumor and immune cell state alterations define Ewing sarcoma heterogeneity

**DOI:** 10.64898/2026.11.30.770377

**Authors:** Abbe Pannucci, Allegra G. Hawkins, Elina Mukherjee, Jessica D. Daley, Shireen S. Ganapathi, Chrissy T. Nguyen, Dusan Pesic, Joshua A. Shapiro, Stephanie J. Spielman, Elissa Boguslawski, Lea F. Surrey, Lauren Gutstein, Patrick Azar, Emily Stockfisch, Azfar Neyaz, Ivy John, Jennifer Picarsic, Yutaro Tanaka, Byron Butaney, Riaz Gillani, Brian D. Crompton, Jessica L. Davis, Damon R. Reed, Adam Shlien, Theodore W. Laetsch, Rajen Mody, Elizabeth R. Lawlor, Filemon S. Dela Cruz, Jovana Pavisic, Patrick J. Grohar, Jaclyn N. Taroni, Anthony R. Cillo, Kelly M. Bailey

**Author notes:** denotes co-first authorship (Abbe Pannucci, Allegra G. Hawkins). denotes co-senior authorship (Anthony R. Cillo, Kelly M. Bailey). **Corresponding author**: Kelly M. Bailey, 5-123 Kellen Building, 305 4^th^ Ave SW Rochester, MN 55902.

## Abstract

Relapsed Ewing sarcoma (EwS) is nearly uniformly fatal. Malignant cell heterogeneity and the tumor microenvironment (TME) contribute to disease progression and metastases, and understanding which features are relevant over the disease course is needed. We established a multi-institutional collaborative effort to study high-risk EwS. From our cohort of 105 unique specimens, we performed single-cell RNAseq and applied novel computational workflows to annotate 506,206 cells and define recurrent tumor metaprograms (MP). We modeled TME trajectories using paired primary and metastatic samples and found that tumor and immune features together describe TME changes during disease progression. We discovered a subset of patients with an inflamed tumor MP and associated immune infiltration in metastatic disease. We uncovered that tumors with chromosome 16 loss are associated with abrogated tumor antigen processing/presentation and reduced immune cell infiltration. Our study provides new insights into EwS and provides a framework for retrospective genomic analyses of cancer patient cohorts.

**Highlights:**

- Archival paired patient tumors from a multi-institutional effort enabled a longitudinal dissection of high-risk Ewing sarcoma
- Consensus NMF identified 7 recurrent tumor metaprograms across patients
- Interplay between tumor metaprograms and immune subsets defines the tumor microenvironment of high-risk Ewing sarcoma
- Chromosome 16q loss is associated with reduced tumor antigen processing and presentation and low tumor immune cell infiltration

## Introduction

Despite major advances in cancer therapy, metastatic disease and disease recurrence remain a significant clinical challenge and overall cause of cancer-driven mortality [1, 2]. Key drivers of disease recurrence and metastasis across cancer include intratumoral heterogeneity, tumor cell plasticity, and subpopulations of tumor cells that persist following upfront therapy [3-5]. Advanced single-cell RNA sequencing (scRNAseq) technologies offer an opportunity to interrogate these tumor cell subpopulations and components of the tumor microenvironment (TME) that contribute to this clinical challenge. In triple-negative breast cancer, scRNAseq has been utilized to identify tumor cell subpopulations driving therapy resistance and metastasis [6]. Similarly, in glioblastoma the use of scRNAseq on treatment naïve and resistant tumor samples identified pathways driving tumor resistance [7, 8]. In pediatric malignancies, which often harbor a low mutational burden, scRNAseq has revealed distinct tumor cell states, including therapy-resistant populations, as demonstrated in rhabdomyosarcoma [9]. Collectively, these studies highlight the ability of scRNAseq to dissect tumor heterogeneity and identify cellular programs in the tumor microenvironment that contribute to therapy resistance and relapse across tumor types.

Identifying drivers of disease progression and metastasis is a particular challenge in rare cancers, including Ewing sarcoma (EwS). EwS is a fusion oncoprotein-driven (FET::ETS family member fusions, most commonly *EWSR1::FLI1*) [10, 11] bone and soft tissue tumor primarily diagnosed in the pediatric and adolescent and young adult (AYA) population [12]. For patients with upfront metastatic or relapsed disease, outcomes remain dismal [2, 13], and there is a clear need to understand the biology of tumor heterogeneity and the corresponding TME in aggressive EwS to develop novel treatment approaches. Significant advances over the past decade have defined molecular subtypes of EwS that may improve patient stratification and inform treatment approaches for these patients [14-20]. However, significant gaps remain in our understanding of how EwS tumor cell heterogeneity and lineage plasticity contribute to therapeutic response and resistance, patient outcomes, and risk of disease recurrence. Beyond tumor cell states, an understanding of the interplay between antitumor immunity and tumor biology also remains underexplored.

Prior scRNAseq studies of EwS cell and patient-derived xenograft (PDX) models have elucidated the multiple transcriptional states that EwS tumor cells occupy and have advanced our understanding of how the fusion oncoprotein EWSR1::FLI1 modulates these transcriptional programs across individual EwS tumor cells [5, 21-23]. To better capture tumor cell–extrinsic interactions with the TME and how these evolve across treatment and relapse, some studies have applied scRNA-seq to primary EwS patient tumor samples including tumor cells and immune cell subsets [24-29]. These analyses highlight the high transcriptional heterogeneity among Ewing sarcoma tumor cells, identify tumor cell states linked to developmental programs [26], and define the diverse immune and stromal populations in the EwS TME [24, 25, 27-29]. However, Due to the rarity of tumor samples from patients with EwS, to date, this has precluded large-scale longitudinal studies characterizing tumor and TME heterogeneity on an individual patient, single-cell level. Currently available scRNAseq patient tumor datasets in EwS are limited by small patient cohorts (n=1-18), infrequent inclusion of paired or longitudinal tumor samples, and variability in analytical pipelines and cell-state annotation strategies. These differences complicate cross-study comparisons and integration, leaving the full spectrum of tumor cell and TME heterogeneity in EwS incompletely defined. This underscores the need for a larger scRNAseq resource that systematically annotates single-cell datasets derived from clinically paired patient tumors.

Here, we generated the largest scRNAseq dataset of paired (2+ samples from the same patient collected longitudinally) patient-derived EwS tumors to date (and one of the largest paired sample scRNAseq datasets in cancer), enabling systematic characterization of tumor cells and the cells that comprise the TME. This resource focuses exclusively on paired formalin-fixed paraffin embedded (FFPE) tissues tumor samples from patients with EwS spanning local and metastatic sites, longitudinal treatment, and relapse to define dynamic changes in tumor cell states and microenvironmental populations. Given the rarity of paired patient samples for EwS, a multi-institutional collaboration across nine institutions was established. Samples were uniformly bioinformatically processed and annotated to create a harmonized dataset. By leveraging archival FFPE tissue and a harmonized analytical framework in collaboration with ALSF, we overcome a major barrier to longitudinal characterization of this rare malignancy and create a publicly available resource for investigating tumor-intrinsic and microenvironmental heterogeneity. The processed data, including cell type annotations and tumor cell state information, are openly available on the Single-cell Pediatric Cancer Atlas (ScPCA) Portal [30]. From this unique resource, we found 7 distinct metaprograms that recur across EwS patients. Although EwS is not typically considered immunogenic, we found that immune populations differed between primary and metastatic disease. Using our paired patient data, we modeled TME trajectories from primary to metastatic disease across patients and found four distinct trajectories of primary to metastatic disease progress. Strikingly, we found that one of the trajectories led to an inflamed metastatic tumor, with infiltration of T cell and B cell populations. Further, we found that tumors with chromosome 16q loss are associated with reduced antigen processing and presentation, suggesting potential genomic correlates of such differences in immune infiltration and antigen presentation in EwS. Together these findings further our knowledge of the EwS TME and highlight the utility of this resource.

## Results

### The Sean Karl Cohort: multi-institutional curation of paired samples from patients with Ewing sarcoma

The objective of The Sean Karl Cohort was to catalyze a deeper understanding of relapsed EwS by assessing longitudinal changes in tumor cell states and the TME. This was accomplished through a collaborative effort generating the largest openly shared, processed and annotated longitudinal single-cell RNAseq dataset for Ewing sarcoma. We acquired a multi-institutional collection of paired FFPE samples from patients with EwS (**Figure 1A**). Because EwS is a rare cancer with only approximately 250 patients diagnosed in the United States annually [12], obtaining a significant number of paired patient samples from an individual institution is infeasible and necessitates a large-scale collaborative effort.

**Figure 1.**
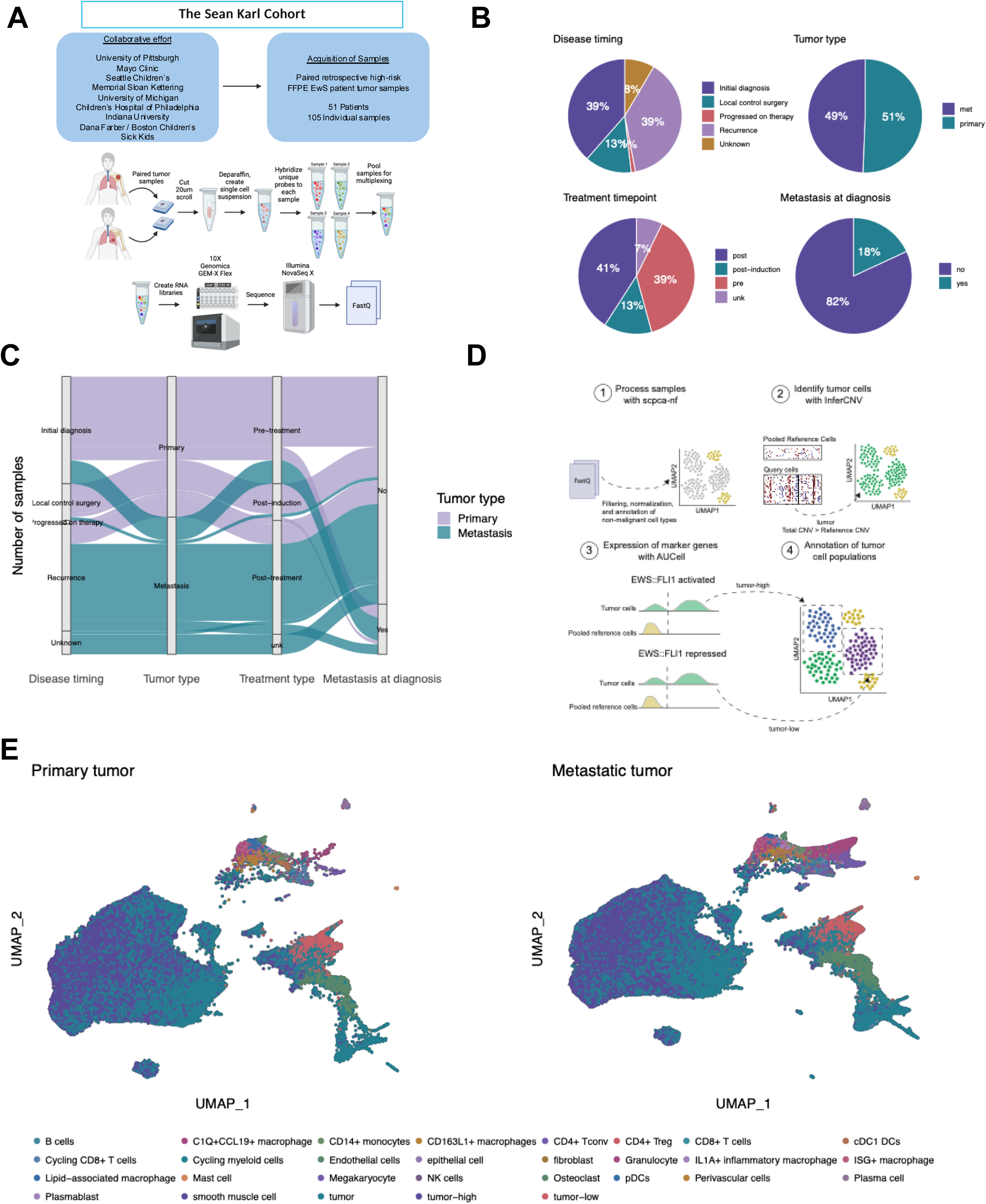
Study design, patient clinical characteristics, and annotation single-cell RNAseq data from a multi-institutional cohort of high-risk Ewing sarcoma patients. **A)** Overview of the Sean Karl Cohort, where paired samples from high-risk Ewing sarcoma patients were collected from 9 institutions. **B)** Breakdown of the clinical characteristics across the 51 unique patients and 106 unique specimens. **C)** Alluvial plot showing the relationships between clinical variables. Most paired samples in this cohort were derived from initial diagnosis primary pretreatment tumors from patients without upfront metastatic disease. **D)** Overview of the 4-step processed used to robustly annotate all cells in this cohort. E) UMAP showing the 472,729 cells between primary and metastatic disease samples.

After identifying 105 specimens, we utilized the 10x Genomics Flex approach (**Methods**) to isolate cells from FFPE specimens and generate single-cell RNAseq (scRNAseq) expression profiles (**Figure 1A**). Of the collected specimens, 39% were obtained at initial diagnosis and 40% at recurrence or progression. Primary and metastatic tumor sites were represented in approximately equal proportions (**Figure 1B**). Assessment of the relationships between clinical variables revealed that most specimens from initial diagnosis were primary, pretreatment tumors from patients without metastasis; conversely, recurrent samples were most often from patients with metastatic sites after treatment (**Figure 1C**). Overall, the most common type of paired samples we obtained from individual patients was primary tumor at initial diagnosis and recurrent metastatic tumor.

We also established a standardized analytic workflow to consistently annotate cell types and identify recurrent malignant transcriptional states across specimens, enabling systematic comparisons of tumor and microenvironmental heterogeneity across paired patient samples over the disease course in EwS. We employed a custom Nextflow pipeline created for this effort to first annotate tumor versus non-tumor cells (**Figure 1D, Methods**). Briefly, after filtering, normalizing, and annotating non-malignant cell types, tumor cells were identified with Infer CNV. Next, AUCell was used to assess expression of marker genes. As background, the EWSR1::FLI1 fusion oncoprotein that drives EwS results in a classic transcriptional gene signature [1, 31, 32]. Further, it is known that some EwS cells exhibit a distinct transcriptional state known as EWSR1::FLI1 ‘low’ or repressed where the cells have less, but not absent, oncoprotein present [3, 5, 22]. Ewing sarcoma tumor cells were defined by characteristic upregulation (‘high’/activated) or downregulation (‘low’/repressed) of the EWSR1::FLI1 gene signature (**Table 1**). The tumor activated category comprises the largest tumor cell population, accounting for 49% of all tumor cells (209,508 cells). This population also demonstrated an elevated CNV z-score of 3.9, demonstrating significant copy number variation. Additionally, cells that lacked the classic EWSR1::FLI1 activated or repressed gene signatures but demonstrate the presence of an above average number of copy number variants (CNVs) were identified as tumor cells, accounting for 4.5% of all tumor cells (19,179 cells) Given that EwS can exhibit mesenchymal cell features [5, 22] it was especially important to distinguish tumor cells transcriptionally resembling fibroblasts from true fibroblasts. Overall, this approach enabled fractionating tumor populations into tumor-high (enriched for EWSR1::FLI1 upregulated genes, +/- above average CNV), tumor-low (enriched for EWSR1::FLI1 downregulated genes, +/- above average CNV), and tumor (enriched for above average CNVs). **Figure S1A** shows example UMAPs of tumor populations from two samples, while **Figure S1B** shows enrichment scores for tumor associated gene signatures. CNV scores varied across patients (**Figure S2A**) but were not significantly different between primary and metastatic disease (**Figure S2B-C**). We applied this workflow across the cohort to generate a uniformly annotated single cell atlas of EwS (**Figure 1E**). The processed and annotated data from all samples are publicly available as part of the Single-cell Pediatric Cancer Atlas Portal.

### Identification of recurrent tumor metaprograms across Ewing sarcoma

To identify recurrent malignant transcriptional programs across patients, we applied consensus non-negative matrix factorization (cNMF) on each individual sample and clustered similar NMF programs into recurrent gene expression programs using an open-source custom workflow (https://github.com/AlexsLemonade/ews-nf) (**Figure 2A**). This approach decomposes transcriptional heterogeneity into co-expressed gene programs (metaprograms, MPs) and quantifies their activity across individual cells. We evaluated solutions to determine the optimal number of MPs. We generated a range of MPs (from k=5 to 25) and rigorously assessed metrics (effective sample size, correlation, coherence, gene set specificity, and coefficient of variation) designed to interpret the quality and biologic interpretability of the MPs (**Figure 2B**). Based on these metrics, k=7 was selected as the optimal value number of MPs based on agreement across measures of MP quality.

**Figure 2.**
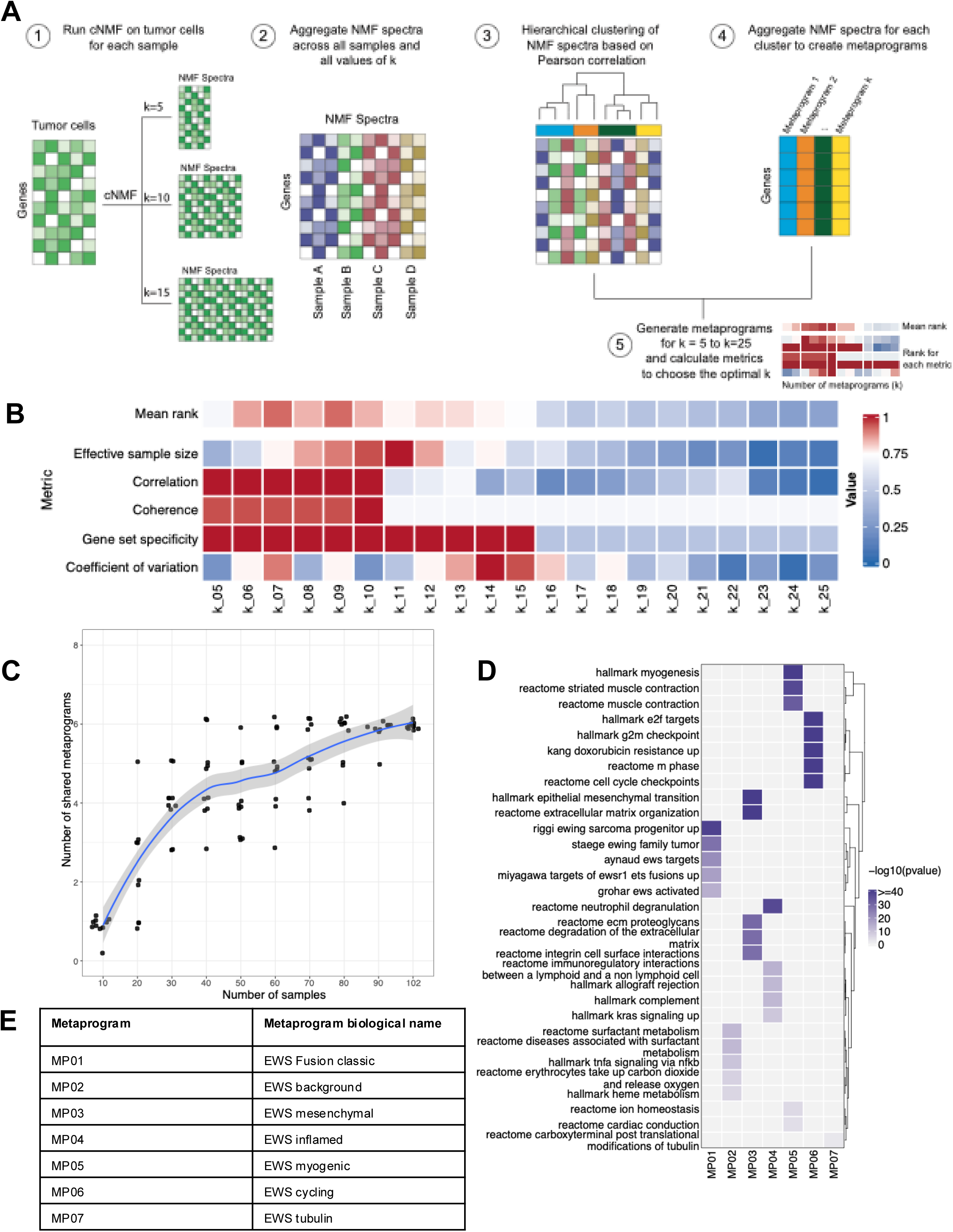
Identification of 7 recurrent metaprograms across high-risk Ewing sarcoma by consensus non-negative matrix factorization. **A)** Overview of the consensus non-negative matrix factorization (cNMF) workflow used to identify metaprograms across tumors cells. **B)** Quantitative selection of the number of metaprograms via optimization of mean rank across 5 metrics and a range of 20 different sets of metaprograms (from k=5 to k=25). Ultimately, k=7 metaprograms were selected. **C)** Assessment of metaprogram discovery based on patient cohort size. Previous studies with few samples have been limited in the number of metaprograms that could be discovered. Our patient cohort reaches a plateau in metaprogram discovery. **D)** Correspondence between metaprograms and functional gene sets enables identification of functions associated with each metaprogram. **E)** Biological pathway informed naming of metaprograms.

Having defined seven recurrent MPs across the full cohort, we next asked whether this architecture is recoverable from small cohorts on the scale of previously published EwS scRNAseq datasets. We specifically quantified the recovery of MPs across incrementally larger random subsets of samples from our cohort to determine the number of samples at which the full complement of MPs could be resolved (**Figure 2C; Methods**). Recovery of all seven metaprograms was not consistently achieved until approximately 90 specimens were included, suggesting that substantially larger cohorts are needed to capture the full diversity of transcriptional programs identified in this dataset. Prior single-cell datasets for Ewing sarcoma contained fewer than twenty samples [24, 27], a sample number that falls in the linear portion of the MP saturation curve, suggesting that historically, EwS studies likely missed programs when investigating tumor heterogeneity. These findings highlight the value of large-scale profiling for identifying recurrent malignant programs, including those that may be underrepresented in smaller cohorts.

### Gene set enrichment in the seven EwS metaprograms

To better understand the biological relevance of each identified MP, we performed over representation analysis across the seven MPs (**Methods**) using curated gene sets (**Figure 2D**). We found that MP01 demonstrated a strong, classic EWSR1::FLI1-induced gene signature. EWS Mesenchymal (MP03) was enriched for genes associated with epithelial-to-mesenchymal transition (EMT) and extracellular matrix proteins. These features are also dominant in the EWSR1::FLI1 “low” state [5, 33]. MP04, MP05, and MP06 highlight tumor cell states that demonstrate strong inflammatory, muscle biology, and cell cycle states, respectively. MP02 and MP07 were not strongly enriched for clear biological signals in this analysis and warrant further investigation. Moving forward, these metaprograms will be referred to by their biologically defined names (summarized in **Figure 2E**). Across the cohort, EWS Fusion classic (MP01) was the most frequent MP (average of 39% of tumor cells within a sample), followed by EWS cycling (MP06, average of 28% of tumor cells within a sample), and EWS mesenchymal (MP03, average of 24% of cells within a sample; **Figure S3**).

### Metaprograms demonstrate distinct distributions across tumor clusters

We next evaluated the relationship between standard clustering-based approaches, tumor cell types (tumor-high, tumor and tumor-low), and MPs to better understand the biological insights that could be ascertained with each type of analysis. We first isolated all tumor cells (**Figure 1D**) and then visualized Leiden clusters, tumor cell types, and MPs where cells are labeled based on the dominant metaprogram within a given cell (**Figure 3A**, left, middle and right panels, respectively). This revealed Leiden clusters are the most granular measure, tumor cell types are enriched across clusters, and MPs generally appear to collapse related clusters into MPs. These different analytical techniques yield different levels of insight into tumor cell subsets present across patients. Importantly, we found that MPs were more correlated within a given MP versus between MPs and that MPs were not strongly correlated with one another (**Figure 3B-C**).

**Figure 3.**
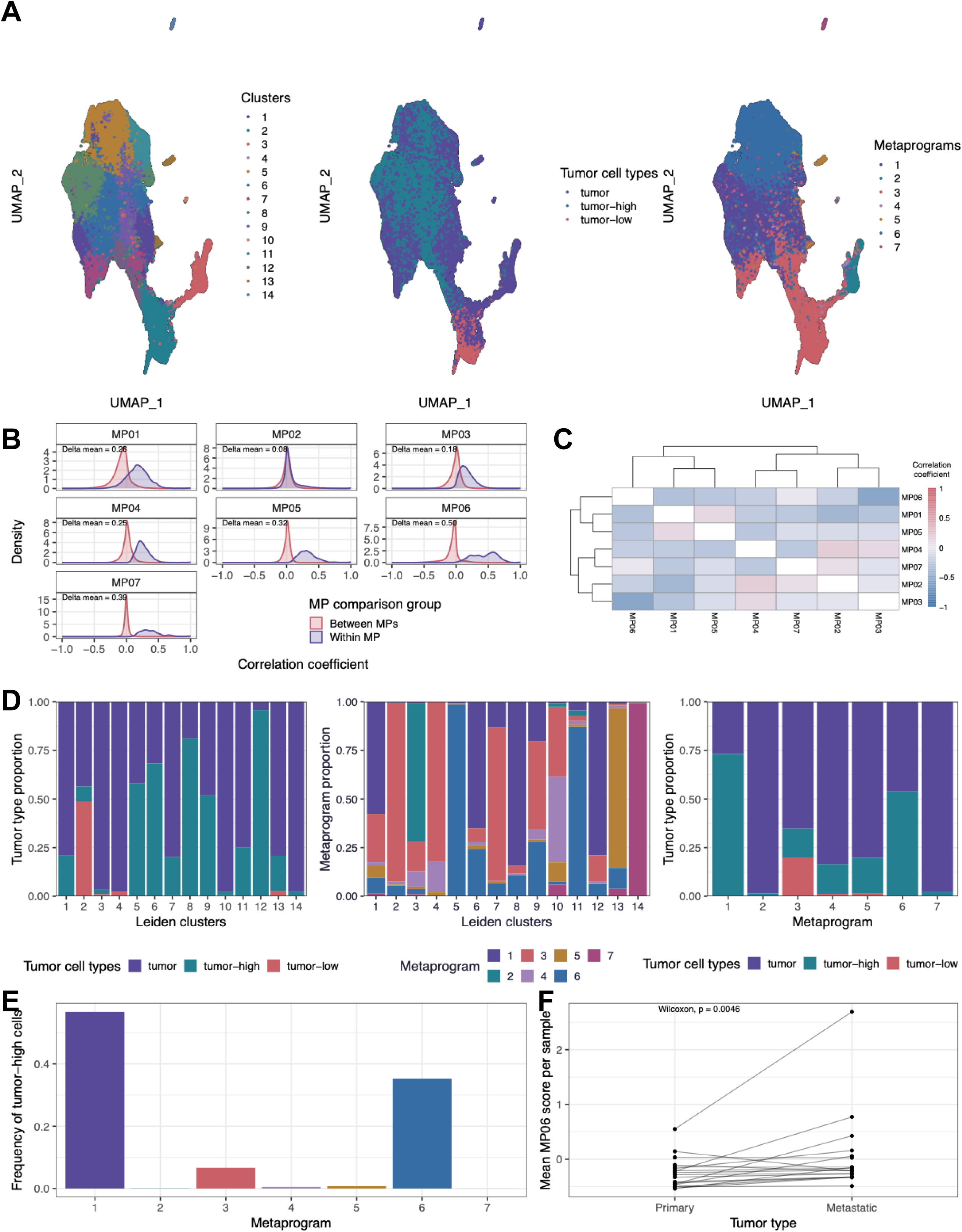
Interrogation of tumor metaprograms reveals two major states of tumor-high tumor populations. **A)** UMAPs showing standard Leiden-based clustering of tumor populations (left panel), the three major tumor cells states (middle panel), and the highest metaprogram score per cell (right panel). The metaprograms encompass many of the individual Leiden clusters into a small number of recurrent metaprograms. **B)** Within-metaprogram correlations and stronger than between metaprogram correlations, demonstrating that metaprograms are internally coherent. **C)** Correlation heatmap between metaprograms shows limited correlations between metaprograms, demonstrating that the provide unique information consistent with the objective of cNMF. **D)** Barplots showing the frequency of tumor types across Leiden clusters (left panel), metaprograms across Leiden clusters (middle panel), and metaprograms across tumor types (right panel). **E)** Tumor-high cells exhibit either EWS Fusion classic (MP01) or EWS cycling (MP06), demonstrating that tumor-high cells encompass two recurrent states across donors. **F)** EWS cycling MP scores are higher in metastatic disease versus primary disease, revealing that tumor-high populations are more frequently proliferating in metastatic disease.

We next quantified the relationships between Leiden clusters, tumor clusters, and MPs. First, we found that Leiden clusters were generally enriched for tumor type, although significant mixing was observed within clusters (**Figure 3D**, left panel). We also found that MPs tended to not strongly associate with a given cluster but instead were spread across clusters suggesting that clustering versus MPs provide unique information about tumor cell states (**Figure 3D**, middle panel). Finally, we also found that tumor-low and tumor-high cells were present across several MPs. Tumor-low cells were associated with EWS mesenchymal (MP03), and tumor-high cells were mostly associated with EWS Fusion classic (MP01) and EWS cycling (MP06) (**Figure 3D**, right panel and **Figure 3E**). When interrogating the proportion of tumor-high cells in EWS cycling (MP06), we found that there were significantly (p=0.0046) higher average MP06 scores in metastatic versus primary disease (**Figure 3F**). Overall, MP dissection of tumor populations uncovered unique information about the underlying tumor cell states, including that tumor-high cells were predominantly in two MP states.

### Immune composition of primary and metastatic tumor differs, with major changes in myeloid subsets

Beyond tumor cell subsets, we also identified robust and diverse immune infiltration in the EwS TME. After re-clustering only hematopoietic cells, we identified a total of twenty-one unique immune cell populations across 31,742 immune cells (**Figure 4A**). The most frequent immune cells were myeloid cells (44% of all immune cells), with C1Q+CCL19+ macrophages (11% of all immune cells) and CD163L1 macrophages (8.6% of all immune cells) being the most frequent immune cell subsets (**Figure 4B**). We next performed hierarchical clustering to identify whether specific immune subsets are correlated (**Figure 4C**). Of the 4 clusters of immune populations identified, we found that cluster 1 was associated with high proportions of macrophages, while cluster 3 was associated with robust T cell infiltration (**Figure 4C**). We next visualized specific correlations between immune cell subsets and found that CD14+ monocytes (not macrophages) were correlated with conventional CD4+ T cell (Tconv) infiltration (**Figure 4D**). CD4+ Tconv were correlated with CD8+ T cells and Mast cell frequencies and negatively correlated with CD163L1+ macrophages (**Figure 4D**).

**Figure 4.**
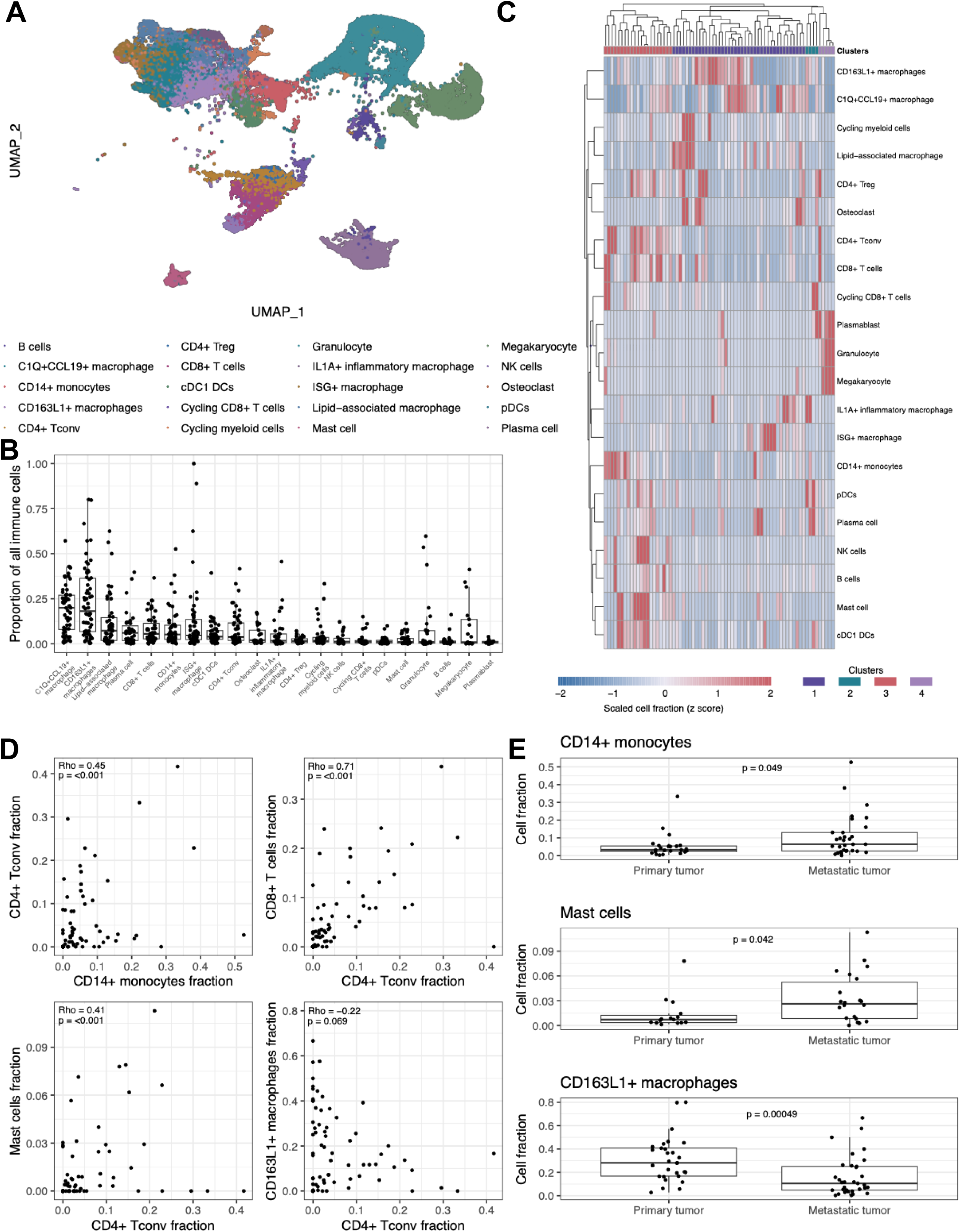
Diverse immune populations infiltrate the TME of Ewing sarcoma and are associated with disease state. **A)** UMAP showing refined immune cell clustering from the TME of Ewing sarcoma samples across the entire cohort. **B)** Proportion of immune cell subsets across samples reveals that macrophages are the predominant immune cells in the TME, but that T cell subsets can also be frequently detected. **C)** Hierarchical clustering of immune cell subsets across tumors revealed 4 clusters of immune cell infiltration. Cluster 3 was characterized by cDCs, T cells, and Mast cells and a low proportion of macrophages while cluster 1 was enriched for macrophages and had a low frequency of T cells. **D)** Correlations between immune cell subsets is consistent with the clusters observed in (C). **E)** CD14+ monocytes and Mast cells were more frequently detected in metastatic disease, while CD163L1+ macrophages were more frequent in primary tumors.

We also interrogated several immune populations with greater granularity, including T cell subsets across the EwS TME. Re-clustering of all T cells only revealed distinct subsets of T cells (**Figure S4A**). Differential gene expression analysis across T cells clusters revealed expected subsets such as regulatory T cells, effector CD8+ T cells, and exhausted CD8+ T cells (**Figure S4B**). When we interrogated which T cell clusters were associated with primary versus metastatic disease, the only cluster that was significantly different was cluster 0, which was associated with a Tconv Th17 type reflected by high expression of *RORC*, *CCR6*, *IL23R*, and *MAF* among other genes. This Th17 phenotype was more frequent in metastatic versus primary disease (**Figure S4C**).

Next, the myeloid subsets were interrogated in greater detail, attributing unique differentially expressed genes to specific myeloid subsets (**Figure S5A-C**). Interestingly, when we interrogated myeloid subsets as a proportion of all myeloid cells in primary versus metastatic disease, we found that the composition of myeloid cells differed significantly between primary and metastatic disease (**Figure S5D**). Metastatic tumors had higher frequencies of C1Q+CCL19+ macrophages, interferon stimulated gene (ISG+) macrophages, CD14+ monocytes (p=0.049), and cDC1 DCs, while CD163L1+ macrophages (p=0.00049) and lipid-associated macrophages were more frequent in primary disease (**Figure 4E**, **S5D**). Overall, the myeloid composition differs significantly between primary and metastatic disease.

Finally, we interrogated mast cell subsets since mast cells were significantly (p=0.042) elevated in metastatic disease (**Figure 4E**). Clustering of mast cells showed 3 clusters, with more mast cells present in metastatic disease (**Figure S6A-B**). Differentially expressed genes revealed that cluster 0 was reflective of mature, activated mast cells expressing genes such as *RHEX*, *STX3*, *SIGLEC8. ADRB2, IL18R1,* and *PI3KR6*. Cluster 1 did not align strongly with known mast cell states by differentially expressed genes, but cluster 2 was associated with *IL5* and *IL13* expressing mast cells. However, these clusters did not differ in frequency between primary and metastatic disease, suggesting that it mast cell states are similar in primary and metastatic disease, but the abundance of mast cells is significantly higher in metastatic states (p=0.042).

Analysis of immune cell frequencies and subsets revealed a surprisingly diverse array of immune cell populations and states in the EwS TME. Importantly, we identified several co-occurring immune cells subsets within the EwS TME and observed differences in both immune cell frequencies and states between primary and metastatic disease.

### Evolution of the TME from primary to metastatic disease identifies unique trajectories

We next leveraged the paired primary and metastatic samples in this unique cohort of high-risk EwS to determine whether changes in the TME during metastatic progression followed recurrent patterns across patients (**Figure 5A**). To achieve this, we established a shared principal component space based on the relative frequencies of malignant and nonmalignant populations cell populations within each sample. We defined patient-specific TME trajectories as displacement vectors connecting primary and metastatic disease states in this space. Using cosine dissimilarity and partitioning around medoids, we identified four groups of patients exhibiting similar directions of TME remodeling, independent of the magnitude of compositional change (**Methods**). To visualize these trajectories, we identified pairs of principal components that captured the greatest mean trajectory displacement within each group (**Figure 5B**). For example, trajectory 3 is best viewed using PCs 2 and 4 since that captures the longest trajectory length. Visualizing trajectories 3 and 4 using individual patients and average trajectories across all patients highlights the unique nature of each primary to metastatic trajectory (**Figure 5C**). Trajectories 1 and 2 are visualized in **Figure S7**. Collectively, these analyses identified recurrent directions of TME remodeling across patients despite heterogeneity in their primary and metastatic disease states.

**Figure 5.**
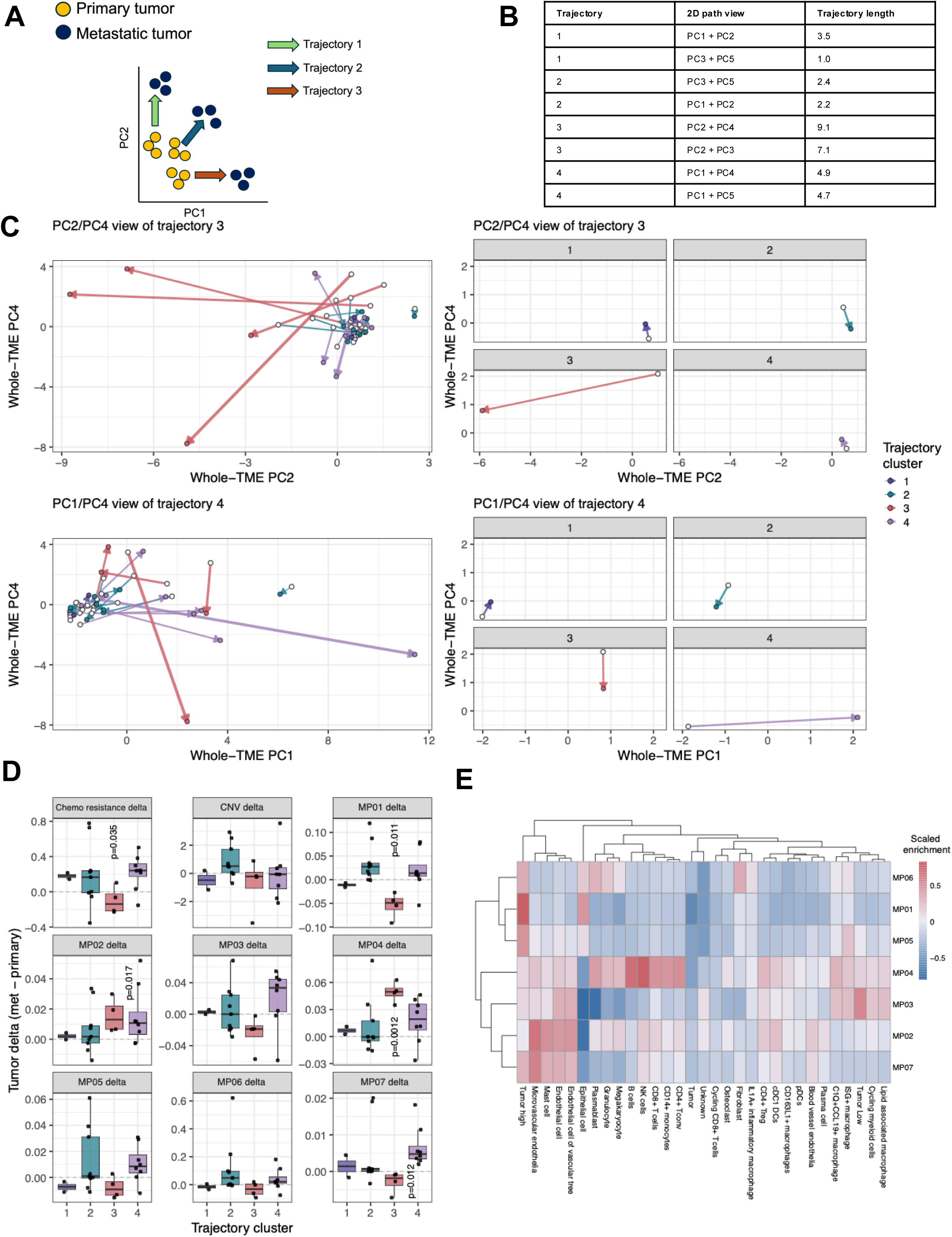
Primary to metastatic tumor trajectory analysis reveals that a tumor-inflamed metaprogram is associated with increased immune infiltration in a subset of Ewing sarcoma. **A)** Conceptual diagram showing how trajectories from primary to metastatic tumors can be inferred. **B)** Table showing the two-dimensional principal component axes that capture that largest component of path length across the 4 inferred trajectories. The view that captures the longest trajectory length is the most informative. **C)** Two-dimensional view of trajectory 3 from primary to metastatic disease across all individual patients (left panel) and the average trajectory across all patients for trajectory 3 (right panel). Two-dimensional view of trajectory 4 from primary to metastatic disease across all individual patients (left panel) and the average trajectory across all patients for trajectory 4 (right panel). Tumor-intrinsic variable differences from primary versus metastatic disease and their associations with each trajectory reveals several variables associated with each trajectory. A higher EWS Inflamed MP04 delta is strong associated with trajectory 3. **E)** The EWS Inflamed MP04 metaprogram is associated with enrichment of immune cell subsets including T cell subsets.

We next sought to determine whether these patterns of TME remodeling were accompanied by changes in malignant cell states. We identified significant changes in a subset of malignant cell features between primary and metastatic disease within individual trajectory groups. Trajectory 2 was associated with significantly higher levels of EWS background (MP02) and EWS tubulin (MP07), states that need further biologic exploration. Trajectory 1 was associated with higher levels of EWS Fusion classic (MP01). Interestingly, we found that trajectory 3 was associated with significantly lower levels of chemotherapy resistance signatures and EWS Fusion classic (MP01) scores, but higher levels of EWS Inflamed (MP04) scores (**Figure 5D**), suggestive of an inflamed tumor state. Consistent with this observation, sample-level EWS Inflamed scores were associated with higher relatively frequencies of multiple immune populations including B cells, NK cells, and T cells (**Figure 5E**). Together, these findings identify recurrent patterns of TME remodeling accompanied by changes in malignant cell states, including a shift toward a more inflamed state during metastatic progression.

### Loss of chromosome 16q correlated with reduced immune infiltration

To better understand how EWS Inflamed (MP04) is associated with primary versus metastatic disease, we first evaluated the mean EWS Inflamed MP score for each individual patient in primary (n=45) versus metastatic (n=56) disease sites (**Figure 6A**). The EWS Inflamed signature was significantly (p=0.016) higher in metastatic versus primary disease site. Further, we also interrogated the relationship between patients with high EWS Inflamed signatures and the EWS Fusion MP signature, which showed that patients with high EWS Inflamed (MP04) had low levels of the EWS Fusion classic MP (MP01) (**Figure 6B**). Next, we evaluated which features were most strongly associated with the EWS Inflamed metaprogram. This analysis demonstrates the inverse relationship of chromosome 16 loss and the presence of EWS Inflamed (MP04); other features were associated, but with a lesser magnitude (**Figure 6C**). Chromosome 16 loss is a known copy number variant described in Ewing sarcoma [16], but has not been previously appreciated to play a specific role with respect to immune infiltration in metastatic disease.

**Figure 6.**
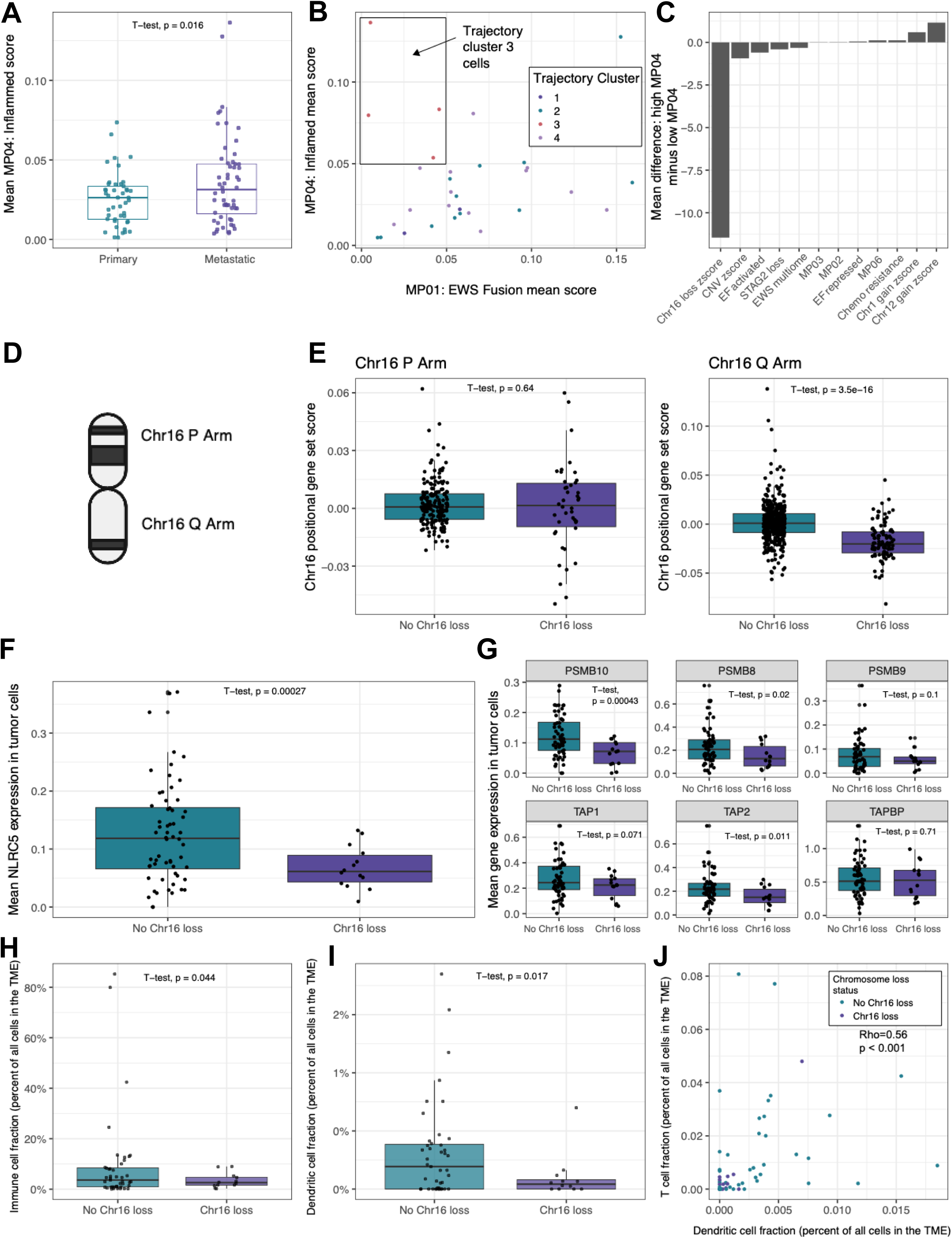
NLRC5 insufficiency contributes to poor antitumor immunity in a subset of metastatic Ewing sarcoma. **A)** MP04 (EWS Inflamed) is an inflamed metaprogram that is significantly elevated in metastatic versus primary disease. **B)** Trajectory 3 cells are enriched for EWS Inflamed (MP04) and have low EWS Fusion classic (MP01) scores. **C)** Chromosome 16 loss (Chr16 loss z-score) is strongly associated with low levels of MP04. **D)** Diagram showing the P and Q arms of Chr16. **E)** Positional gene set enrichment analysis shows no difference in Chr16 P arm between samples with and without Chr16 loss (left panel), whereas a significant difference is observed for the Q arm. These results demonstrate that loss of the Q arm drives Chr16 loss. **F)** *NLRC5* is present on the Q arm of Chr16 and shows significantly lower gene expression in patients with Chr16 loss. **G)** NLRC5 is a dominant regulator of antigen processing and presentation. Correspondingly, Chr16 loss is associated with lower expression of genes involved in the proteasome and antigen presentation. **H)** Chr16 loss is associated with significantly lower levels of immune infiltration. **I)** Chr16 loss is associated with lower dendritic cell proportions in the TME. **J)** Dendritic cell fractions are correlated with T cell proportions in the TME, and patients with Chr16 loss have low levels of both.

We next used positional gene sets available from the Molecular Signatures Database to ascertain whether chromosome 16 (chr16) loss was the entire chromosome, the p arm, or the q arm (**Figure 6D**). Positional gene set enrichment between patient tumors with no chr16 loss and those with loss of chr16 demonstrated that loss of the q arm drives this effect (**Figure 6E**). Given that this chromosomal loss was associated with the absence of a tumor inflamed signature, we next evaluated whether any genes on chr16q contribute to antitumor immunity. One candidate gene is *NLRC5*, which is a master regulator of antigen processing machinery [34]. Analysis of tumor cell specific expression of *NLRC5* across patients revealed significantly (p=0.00027) lower expression in patients with chr16 loss (**Figure 6F**). To determine whether reduced expression of *NLRC5* was associated with changes in the antigen processing and presentation machinery in tumor cells, we next interrogated several proteasomal genes (*PSMB8*, *PSMB9*, *PSMB10*) and antigen presenting genes (*TAP1*, *TAP2*, *TAPBP*) and found their expression was nearly uniformly lower (**Figure 6G**). Reduced *NLRC5* and antigen-presentation gene expression in tumors with chromosome 16q loss is consistent with a potential immune-evasion mechanism.

With also examined immune cell infiltration and found that Chr16 loss is associated with significantly lower immune infiltration (p=0.044, **Figure 6H**); interestingly, one of the immune populations that was most affected was dendritic cells (**Figure 6I**). Reduced dendritic cell frequencies may correlate with impaired ability to bring antigens to the lymph node and initiate an immune response. Lastly, we found that the dendritic cell fraction in the TME was significantly correlated with the T cell fraction (**Figure 6J**), suggesting that local presentation of antigen by dendritic cells in the tumor could be important for initiating or maintaining T cell-mediated immunity. Overall, our results identified a tumor genomic feature (chr16q loss) in a subset of tumors that corresponded with poor expression of antigen processing and presenting machinery, which was in turn associated with differences in immune-cell composition.

## Discussion

Ewing sarcoma is often initially sensitive to chemo- and radiation therapy but when persistent cells exist and relapses occur, treatment is much more challenging and relapsed disease is most often fatal. Understanding this disease trajectory and how non-genetic tumor heterogeneity contributes to disease progression is essential to developing effective early interventions and underscores the need for studies that define tumor and TME features unique to this aggressive subset of tumors. Here, we present the largest paired, single-cell RNA sequencing dataset of EwS patient tumors published to date. Spanning multiple institutions, this cohort represents the largest uniformly processed, sequenced, and analytically harmonized resource of EwS tumors, providing a comprehensive atlas of malignant, immune, and stromal cell populations as a resource for the community. We identified seven recurrent tumor metaprograms that define conserved malignant cell states across patients, providing a framework for understanding intratumoral heterogeneity and generating new hypotheses regarding tumor biology and potential therapeutic targets. The size and paired nature of this cohort enabled comprehensive characterization of EWSR1::FLI1 tumor-high and tumor-low transcriptional states across primary, metastatic, and longitudinal tumor specimens, providing insight into the dynamic transcriptional plasticity that accompanies disease progression. Together, this publicly available dataset and analytic tool suite provides a standardized framework for investigating both tumor cells and the TME, serving as a foundation for future studies of tumor evolution, relapse, metastasis, and therapeutic resistance.

Our systematic and harmonized approach to annotating EwS tumor cells and defining tumor cell states using EWSR1::FLI1 activated/repressed gene sets and CNV enabled both the identification of oncogene high and low cell states as well as a fibroblast-like malignant cell state. Consistent with previous models demonstrating dynamic EWSR1::FLI1-high and EWSR1::FLI1-low transcriptional programs, we identified these distinct malignant populations across our human patient samples. Whereas EWSR1::FLI1-high (tumor high) cells retained canonical proliferative gene programs, EWSR1::FLI1-low (tumor low) cells exhibited transcriptional features associated with mesenchymal differentiation, extracellular matrix remodeling, and cellular plasticity, consistent with prior experimental and single-cell studies [24]. Fibroblast-like tumor cells have recently been described in EwS, in which a CAF-like malignant cell population characterized by extracellular matrix-associated and mesenchymal transcriptional programs was identified [22]. Consistent with these findings, we identify a fibroblast-like malignant cell population that retains CNVs observed in EWSR1::FLI1-high and EWSR1::FLI1-low malignant tumor populations while simultaneously exhibiting extracellular matrix-associated and mesenchymal transcriptional programs.

Defining the recurrent transcriptional architecture of Ewing sarcoma through this resource also provides a framework for mechanistic and therapeutic studies of tumor cell state biology. For example, future studies should be designed to understand the significance of EWS Inflamed (MP04) tumor cell subpopulations on tumor response to targeted immunotherapies. While checkpoint inhibitor regimens are generally thought to be ineffective in EwS, exceptional responders are noted in clinical trials and the biologic basis of this response has yet to be elucidated. The SARC028 trial testing single agent pembrolizumab reported one patient with Ewing sarcoma (out of 13 total patients with EwS) whose tumor demonstrated partial regression [35]. Our subsequent spatial transcriptomics study of samples from this trial (limited, with only 9 post-pembrolizumab samples available) revealed that the absence of immune infiltration was due to tumor-intrinsic cell states in patients with poor prognosis after checkpoint blockade [36]. As such, tumor intrinsic mechanisms seem to be a major determinant of immune infiltration in EwS.

We also found that tumor chromosome 16q loss was negatively associated with the EWS Inflamed MP and negatively correlated with immune infiltration. Consistent with this observation, *NLRC5* is a master regulator of the antigen processing and presentation machinery [37, 38] and is present on chromosome 16q. Across solid tumors, NLRC5 loss is driven by genomic and epigenetic lesions and is associated with reduced HLA class I gene expression [39]. NLRC5 coordinates expression of HLA class I genes and multiple components of the antigen presentation pathway, including *B2M*, *TAP1*, and *PSMB8/9*, which are required for efficient antigen presentation to CD8+ T cells. Beyond its regulation of HLA class I expression, NLRC5 also promotes expression of antigen-processing machinery, including the immunoproteasome subunits PSMB8 and PSMB9 and the peptide transporter TAP1 [40]. Alterations in immunoproteasome composition can substantially change the repertoire and abundance of peptides presented by MHC class I, suggesting that reduced *NLRC5* may compromise both the quantity and composition of tumor antigens available for CD8+ T cell recognition [41-43]. Thus, chromosome 16q loss may provide a mechanism of immune evasion in Ewing sarcoma through coordinated attenuation of antigen processing and presentation.

In tumor specimens with substantial immune cell infiltration, we also observed a strong correlation between T cell infiltration and conventional dendritic cell (cDC) abundance in the TME. Conventional dendritic cells play central roles in antitumor immunity through antigen presentation, T cell priming, and the recruitment and maintenance of tumor-infiltrating lymphocytes. In particular, cDC1s are specialized for cross-presentation of tumor-derived antigens to CD8+ T cells and can promote their recruitment through the production of chemokines such as CXCL9 and CXCL10 [44]. Recent studies have further demonstrated that intratumoral dendritic cells form organized cellular niches with CD4+ and CD8+ T cells, facilitating local T cell activation, differentiation, and antitumor activity [45, 46]. The coordinated accumulation of cDCs and T cells in immune-infiltrated Ewing sarcomas may therefore reflect the establishment of local antigen-presenting environments that support adaptive antitumor immunity. These observations suggest that the presence and functional state of dendritic cells may be important determinants of effective immune infiltration in EwS.

While recurrent transcriptional programs describe the phenotypic landscape of the disease, regulatory network-based approaches may further identify the regulatory dependencies sustaining individual tumor cell states and reveal state-specific therapeutic vulnerabilities [47, 48]. An equally important next step will be determining whether commonly used preclinical models, including patient-derived xenografts (PDX), faithfully recapitulate the recurrent transcriptional heterogeneity observed in patient tumors. Integrating patient-derived and chemotherapy-treated PDX single-cell datasets may further define how therapeutic pressure remodels tumor cell states, identify mechanisms of intrinsic and adaptive resistance, and guide rational cell state-directed combination therapies.

An important unanswered question for single-cell studies of rare cancers is how many independent patient samples are required to reproducibly resolve the recurrent transcriptional architecture of a disease. To date, published single-cell studies of Ewing sarcoma have profiled only a handful of tumors [24, 25, 27]. Although these studies have provided important biological insights, their limited cohort sizes have made it difficult to robustly define the recurrent transcriptional architecture of Ewing sarcoma. By performing a saturation analysis on the 105 clinically annotated Ewing sarcoma tumors collected across nine institutions, we empirically evaluated how cohort size influences recovery of recurrent tumor metaprograms and the underlying transcriptional architecture of Ewing sarcoma. While several dominant programs, including EWS cycling (MP06) and EWS mesenchymal (MP03) metaprograms, were consistently recovered even in relatively small subsets, discovery of additional metaprograms required substantially larger cohorts to be reproducibly resolved as distinct transcriptional programs. These findings suggest that previous Ewing sarcoma cohorts, while sufficient to identify several dominant components of intratumoral heterogeneity, were likely underpowered to reproducibly resolve the broader recurrent transcriptional architecture of the disease. As increasingly large collaborative single-cell resources are generated, cohort design should be guided not only by specimen availability but also by empirical assessment of whether recurrent biological structure can be reproducibly recovered.

This resource demonstrates how multi-institutional collaborative FFPE collections can be leveraged to create longitudinal single-cell resources in rare cancers. The scale of this clinically paired cohort, harmonized annotations and analytical framework, and public availability of the dataset provide a foundation for systematic comparisons of malignant cell states and TME changes across patients and disease progression. We hope that by utilizing common bioinformatic processing and tumor metaprogram names that future studies using these data will be more easily compared across the community. This rich scRNAseq cohort is an excellent future resource for investigators seeking to understand cell surface target heterogeneity, therapeutic vulnerabilities, pathway predominance, and phenotypic heterogeneity in subsets of EwS tumor states.

## Limitations of the Study

This study specifically focused on patients with paired samples and inherently, patients with multiple events (metastases or relapse) biases the study population toward patients with poor outcomes. Samples were limited to 9 institutions in the U.S. Lastly, while this is the largest single-cell RNAseq analysis of Ewing sarcoma to date, saturation analyses reveal this dataset is at the plateau inflection point suggesting additional samples could be beneficial. Future work will be expanded to examine tumors from patients with no events (excellent 5- and 10-year survival) and additional cases from a heterogeneous national biorepository. These studies are now underway.

## Resource Availability

All summarized data, including annotations and metaprograms from ews-nf, are available on the Single-cell Pediatric Cancer Atlas (ScPCA) Portal, https://scpca.alexslemonade.org/ under project identifier SCPCP000026.

All code used for processing and analyzing data can be found in the following public repositories:

- The **scpca-nf** workflow used for initial processing of all samples can be found at https://github.com/AlexsLemonade/scpca-nf.
- The **ews-nf** workflow used for tumor cell annotation and generation of metaprograms can be found at https://github.com/AlexsLemonade/ews-nf.
- Code to reproduce underlying analysis and generate figures can be found at https://github.com/CilloLaboratory/sk_cohort_manuscript.

## Acknowledgements

We would like to acknowledge all patients and families whose lives are impacted by Ewing sarcoma. We are beyond grateful to patients and families that are willing to participate in research studies – thank you. This work was conducted in honor of Sean Karl. We thank the Sean Karl Foundation for supporting this research and establishing this transformational resource for the community. Our hope is that these data, processing pipelines, and named tumor metaprograms will be used world-wide to continue to discover better ways to treat Ewing sarcoma and better communicate results within the community. This work was also supported in part by the Alex’s Lemonade Stand Foundation Childhood Cancer Data Lab program and through data contribution grants (SCPCP000026, SCPCP000026A). This research was supported in part by the University of Pittsburgh Center for Research Computing and Data, RRID:SCR_022735, through the resources provided. Specifically, this work used the HTC cluster, which is supported by NIH award number S10OD028483. This work also utilized the H2P cluster, which is supported by NSF award number OAC-2117681. Research reported in this publication was also supported by the National Cancer Institute of the National Institutes of Health under Award Number P30CA047904 to UPMC Hillman Cancer Center. ARC is supported by UPMC Hillman Cancer Center start-up funds. KMB is supported by NIH R37CA302677 and the Mayo Clinic Comprehensive Cancer Center K2R program. RG is supported by NIH K08CA276701, Department of Defense Peer-Reviewed Cancer Research Program Fellow Career Development Award, CA220721

## Author Contributions

AP, EM, and KMB isolated nuclei from FFPE and created single-cell RNAseq libraries. AGH, JAS, SJS, CTN, and JNT developed bioinformatics tools and implemented bioinformatics analyses. Many authors contributed to specimen and clinical data curation, KMB coordinated across sites. KMB, AP, AGH, JD, JP and SSG wrote parts of the manuscript. PJG, ARC, and KMB conceived of the study. KMB and ARC supervised the generation of the data, the analysis and interpretation of the data, and the writing of the manuscript. All authors have contributed to the writing and editing of the manuscript and concur with submission.

## Methods

### Patient specimens (Ewing sarcoma)

Pathologists at The University of Pittsburgh/UPMC, Seattle Children’s, Memorial Sloan Kettering, Children’s Hospital of Philadelphia, Indiana University, University of Michigan, and Dana-Farber/ Boston Children’s utilized their local IRB approved protocols for tissue queries and acquisition. The goal was to identify paired tumor specimens from patients with Ewing sarcoma. Of the samples identified, one or two 10 μM scrolls or a single 20 μM scroll were cut from FFPE blocks and placed in a 1.5mL Eppendorf tube. Some specimens were available on slides only (2-4 slides were acquired to obtain a total of 10-20 μM of material). Two paired samples (4 total tumor specimens) were available as frozen material only. Material transfer agreements (MTAs) for deidentified tumor material were established between all sample submitting sites and The University of Pittsburgh. Additionally, data use agreements (DUA) were established between all sites listed above and Sick Kid’s and The Alex’s Lemonade Stand Data Lab to allow for open sharing of data across this collaborative network of sites.

### Fixed Cell Isolation

Sample deparaffination was performed according to the 10X Genomics protocol CG000784 Rev C. Briefly, three xylene washes were performed, followed by a serial rehydration starting with 100% ethanol, then 70%, 50%, and finally 100% H20 before resuspending the deparaffined tissue in PBS. Pestle dissociation and enzymatic digestion were then performed. Cells were pelleted and resuspended in Quenching Buffer B, then counted on a Countess 3 FL automated cell counter. In most cases, 10% Enhancer and 10% glycerol were added to the fixed cell suspension for long-term storage at -80 °C (CG000782).

When starting from a FFPE tissue section on a slide, we followed the same deparaffinization protocol (CG000784), with the additional step of scraping the tissue off the slide after deparaffination. Frozen stored samples were thawed and prepared for sequencing according to CG000784 Post-Storage Processing.

### Gene Expression Library Generation

Gene expression libraries were generated according to the 10X Genomics GEM-X Flex protocol (CG000787 Rev A). A unique human WTA probe barcode was hybridized to each sample in a 42 degree C thermocycler for 16-24 hours. Between 6 and 12 samples were pooled into one library, depending on cell count and concentration. An approximately equal number of cells per unique barcode was included in each pool. Pooled Wash Workflow A was used for each library. Gel beads in emulsion (GEMs) were created for each library pool using the 10X Controller droplet-based approach. Final gene expression libraries were quantified using a BioAnalyzer, then pooled and sequenced on a NovaSeq X.

### Data processing of GEM-X Flex data

All libraries were processed using the open-source Nextflow pipeline, **scpca-nf**, developed and maintained by the Childhood Cancer Data Lab, a program of Alex’s Lemonade Stand Foundation. FASTQ files from all libraries were quantified and demultiplexed using **cellranger multi** with Cell Ranger v9.0.1. **DropletUtils::emptyDropsCellRanger()** [49], https://doi.org/10.1101/2021.05.05.442755 was used to keep any droplets that are likely to be cells, those with FDR <= 0.01. Further filtering was performed to remove cells with a probability of compromise greater than 0.75, as calculated with the **miQC** package [50], and with fewer than 200 genes detected. Gene expression counts from the remaining cells were log-normalized using the deconvolution method with the **scuttle** and **scran** packages as described by Lun, Bach, and Marioni [51]. Gene variance was modeled using **scran::modelGeneVar()**, and the top 2000 high-variance genes were selected using **scran::getTopHVGs()**. High-variance genes were used as input to calculate the top 50 principal components with **scater::runPCA()** and UMAP embeddings with **scater::runUMAP()**.

Non-malignant cell types were annotated using three different automated methods: **SingleR** [52] with the **BlueprintEncodeData** reference available in the **celldex** package [53, 54], **CellAssign** https://doi.org/0.1038/s41592-019-0529-1 with a reference comprised of all marker genes from **PanglaoDB** [55] for all available organs related to bone and soft tissue cancers (bone, connective tissue, embryo, immune system, smooth muscle, vasculature), and **SCimilarity** using the foundation model from **SCimilarity** [56]. An ontology-aware consensus cell type was assigned using the approach described in Hawkins et al. [30].

All code for **scpca-nf** can be found at https://www.github.com/AlexsLemonade/scpca-nf.

### Annotation of tumor cells

Tumor cells (Ewing sarcoma) were annotated using the **ews-nf** Nextflow pipeline, also developed and maintained by the Childhood Cancer Data Lab. Consensus cell types annotated by **scpca-nf** were used to identify likely normal or non-malignant cells. Cells across all samples with a consensus cell type classified as immune or endothelial were pooled to create a normal, non-malignant reference, enabling classification of all remaining cells as either tumor or normal.

**inferCNV** was used with the **i6** HMM to estimate copy-number variation (CNV) in each cell compared to the pooled reference (https://github.com/broadinstitute/inferCNV). The total CNVs per cell were calculated by summing the output from the **i6** HMM across all chromosomes for all cells, including reference cells. The distribution of total CNVs in the reference cells was used to calculate a z-score for each cell. The same approach was used to calculate the z-score for the proportion of Chr1 gain, Chr8 gain, Chr12 gain, and Chr16 loss reported by **InferCNV**. These were chosen as they have been reported as observed CNVs in Ewing sarcoma [15, 17]. Cells with a z-score > 2 for either total CNV or Ewing sarcoma-specific CNVs were classified as tumor cells. Any cell that was not part of the normal reference and was not labeled as a tumor cell was labeled with the consensus cell type output by **scpca-nf**.

Tumor cells are then further classified into tumor-high and tumor-low cells using the **AUCell** package. Tumor-high cells are those with high activity of EWSR1::FLI1 target gene signatures and tumor-low cells are those with high activity of EWSR1::FLI1 repressed gene signatures. Gene sets were obtained from **MSigDB** [57], previous publications [21, 22], and participating investigators (see **Table 1**\).

**AUCell** was used to generate an AUC for each cell and each gene set [58]. The AUC values for all reference cells were used to create a background distribution, and the background distribution’s mean and standard deviation were used to obtain z-scores for each gene set’s AUC results. The mean z-score of all gene sets representing EWSR1::FLI1 target and EWSR1::FLI1 repressed genes was calculated for each cell. Tumor cells with a mean z-score > 2 for the EWSR1::FLI1 target gene sets were classified as tumor-high and cells with a mean z-score > 2 for the EWSR1::FLI1 repressed gene sets were classified as tumor-low.

All code for **ews-nf** can be found at https://www.github.com/ALexsLemonade/ews-nf.

### Identification of tumor cell metaprograms using cNMF

To identify transcriptional programs within tumor cells, we applied consensus non-negative matrix factorization (cNMF) to each sample individually, then integrated results across samples to derive shared metaprograms.

For each sample, raw count data were first subset to all potential tumor cells. These included cells with a z-score > 0 for either total CNV or Ewing sarcoma-specific CNVs as defined by ews-nf. Genes with zero mean expression across tumor cells were excluded prior to factorization. cNMF was run across a range of factorization ranks (k = 5, 10, and 15) with 100 iterations per value of k, using a maximum of 2,000 NMF iterations and a density threshold of 0.1 for consensus spectra generation [59].

To derive metaprograms shared across samples, gene spectra scores from all samples and all values of k were aggregated into a single matrix. Pairwise Pearson correlations were computed between all spectra using pairwise-complete observations. Spectra with a maximum cross-sample Pearson correlation below a threshold of 0.3 were removed as orphan spectra prior to clustering. The remaining spectra were clustered into a specified number of metaprograms by applying Ward’s D2 hierarchical clustering to a distance matrix derived as 1 minus the Pearson correlation matrix. Each metaprogram was summarized as a vector of gene weights computed by averaging spectra scores across all constituent spectra.

### Selection of the optimal number of metaprograms

To select the optimal number of metaprograms (k), we evaluated metaprograms generated across a range of k values (k = 5 to k = 25) using five complementary metrics, each designed to capture a distinct aspect of metaprogram quality.

#### Sample diversity

The normalized effective sample size was calculated for each metaprogram to ensure equal representation of samples within a metaprogram. Shannon’s entropy was computed from the distribution of spectra across samples within each metaprogram, and the effective sample size was derived as the exponent of this entropy (the Hill number of order 1). This value was then normalized by the total number of samples contributing to the metaprogram, such that values approaching 1 indicate approximately equal representation across samples. To assess whether observed values exceeded what would be expected by chance, a permutation-based null distribution was generated by shuffling spectra assigned to each metaprogram 1,000 times while preserving the number of spectra per metaprogram. Empirical p-values were computed and Benjamini-Hochberg correction was applied to control the false discovery rate. For each value of k, we calculated the proportion of metaprograms with a normalized effective sample size that was significantly greater than the null distribution (adjusted p ≤ 0.05).

#### Metaprogram correlation

To assess redundancy among metaprograms, we computed all pairwise Pearson correlations of metaprogram gene weight vectors. For each metaprogram, the maximum correlation to any other metaprogram within the same value of k was recorded. Metaprograms with a maximum correlation exceeding 0.5 were considered redundant. The proportion of non-redundant metaprograms was computed for each value of k.

#### Coherence

To measure whether the spectra comprising a metaprogram were more similar to one another than to spectra in other metaprograms, we calculated metaprogram coherence as the difference in median Pearson correlation between within-metaprogram spectra pairs and between-metaprogram spectra pairs. Metaprograms with a coherence value greater than 0.1 were considered to pass this threshold. To identify the value of k beyond which increasing k no longer meaningfully improved coherence, we applied a modified kneedle algorithm to the median coherence across all metaprograms as a function of k (https://raghavan.usc.edu/papers/kneedle-simplex11.pdf). Briefly, data was smoothed and both axes were normalized to [0, 1]. The point of maximum deviation from the diagonal was assigned the elbow. The value of k at this elbow was assigned a coherence score of 1; values below the elbow received a score of 0.5, and values above received a score of 0.

#### Gene set specificity

Over-representation analysis (ORA) of the top 200 genes for each metaprogram (based on gene weight) was performed using **clusterProfiler::enricher()** against a combined reference comprising MSigDB Hallmark gene sets, Reactome pathway gene sets, disease-relevant MSigDB gene sets, and custom gene sets [57], with all genes detected across tumor cells serving as the background universe. The unpublished custom gene set “neural crest signature” was derived as follows: publicly available paired-end bulk RNA-Seq datasets comprising 41 samples from 13 independent studies [60-71] (GSM8016829, GSM8016828, GSM8016827, GSM8403308, GSM8403307, GSM3666639, GSM3666635, GSM3666631, GSM5240145, GSM5240144, GSM5356001, GSM5356002, GSM5356003, GSM5355997, GSM5355996, GSM5355995, GSM5719537, GSM5719536, GSM5919219, GSM5919220, GSM5919221, GSM5944430, GSM5944431, GSM5944432, GSM5944429, GSM5944428, GSM5944427, GSM5973025, GSM5973024, GSM6041886, GSM6041888, GSM6041887, GSM6122582, GSM6122583, GSM6208709, GSM6208706, GSM6208703, GSM6208700, GSM6235263, GSM6235257, and GSM623525) were analyzed. These datasets include cells undergoing neuroectodermal differentiation from multiple pluripotent parent cell lines. Samples were curated and grouped into wild-type (WT; undifferentiated/parental) and NCC-like (differentiated) conditions based on the study’s annotations. RNA-Seq data acquired from the Sequence Read Archive (SRA) were processed using the Toil RNA-seq pipeline [72] with STAR alignment and RSEM quantification to generate gene-level raw counts. Downstream analysis was performed in R using edgeR [73]. Differential expression between NCC and WT groups was assessed, and genes were retained based on the following criteria: logCPM > 1, log2 fold-change (NCC vs WT) > 1, nominal p-value < 0.05, and false discovery rate (FDR) < 0.05. Filtered genes were ranked by log2 fold-change, and the top 250 upregulated genes were selected to define the NCC gene signature.

Gene sets with Benjamini-Hochberg adjusted p-values ≤ 0.05 were considered significant. For each significant gene set, specificity was defined as 1-(m-1)/(K-1), where m is the number of metaprograms in which that gene set was significant, and K is the total number of metaprograms. A score of 1 indicates that a gene set is unique to a single metaprogram, and a score of 1/m indicates that a gene set is shared across all metaprograms. Mean specificity was averaged across all gene sets and all metaprograms for each k. A permutation-based null distribution was constructed by shuffling the gene sets assigned to each metaprogram 1,000 times, preserving the number of significant gene sets per metaprogram and weighting gene sets by their observed frequency across metaprograms. An empirical p-value was computed, and Benjamini-Hochberg correction was applied; values of k with a significantly greater mean gene set specificity than expected by chance (adjusted p ≤ 0.05) were assigned a score of 1, and all others were assigned a score of 0.

#### Coefficient of variation

Cell scores for each metaprogram were computed as the dot product of the top 200 gene weights and quantile-normalized expression counts across all tumor cells. The coefficient of variation (CV) was calculated across all cells for each metaprogram. To assess whether the observed CV exceeded that expected by chance, a null distribution was constructed by shuffling the genes in the gene-by-metaprogram weight matrix and recalculating scores and CV 1,000 times. Empirical p-values were computed, and Benjamini-Hochberg correction was applied. The proportion of metaprograms with a CV significantly greater than the null (adjusted p ≤ 0.05) was computed for each value of k.

#### Ranking and selection

Each of the five metrics was summarized to a single value per k on a [0, 1] scale as described above. For each metric, values of k were ranked in ascending order, with tied values receiving the same maximum rank. Ranks were normalized by dividing by the total number of k values evaluated such that a value of 1 indicates a metric has the highest possible rank. The optimal k was defined as the value with the highest mean normalized rank across all five metrics. In the case of a tie, the value of k with the highest rank for the CV calculated from metaprogram scores was considered the optimal value of k.

### Tumor data pre-processing, integration, dimensionality reduction and unsupervised clustering

The integrated master single-cell dataset was subset to include only cells annotated as tumor lineages (tumor-high, tumor, and tumor-low), yielding a final cohort of 461,000 cells. Data integration was performed using single-cell Variational Inference (scVI) [74] via the scvi-tools Python library [75]. The generative neural network was configured with 2 layers, a 30-dimensional latent space, and modeled using a negative binomial gene likelihood distribution. The resulting 30-dimensional batch-corrected latent space was extracted for all downstream analyses.

Downstream graph construction and dimensionality reduction were executed using the Scanpy framework [76] utilizing the batch-corrected scVI latent space. A k-nearest neighbors (kNN) graph was computed using 25 neighbors. Non-linear dimensionality reduction was performed via Uniform Manifold Approximation and Projection (UMAP) with a minimum distance parameter of 0.3. Unsupervised clustering was performed on the neighborhood graph using the Leiden algorithm [77] and at a resolution parameter of 0.8.

### Immune cell clustering

To refine immune cell subsets, we bioinformatically isolated and re-clustered all cells that were initially annotated as immune cells with cells with scpca-nf. For re-clustering, we implemented several integration approaches including scVI, rPCA (Seurat), and CCA (Seurat) but found that these approaches over-corrected potential batch effects across patients. The best separation of cells was ultimately obtained using a standard normalization and dimensionality reduction.

After the initial dimensionality reduction, we further bioinformatically isolated and re-clustered major immune lineages to robustly identify subsets as we have previously described [29, 78, 79]. Briefly, we identify myeloid subsets, T cell subsets, and mast cell subsets using this approach. These refined annotations were ultimately merged back into the overall dataset to enable a granular description of cell states at the top level of the dataset.

### Trajectory analysis

To characterize changes in TME composition between primary and metastatic disease, we combined cell annotations from the overall single-cell dataset with refined immune cell annotations. Refined immune annotations replaced the corresponding broad annotations where available. We retained cell populations observed in at least 10 samples and calculated each population’s frequency within each primary or metastatic sample, using the total number of retained cells as the denominator. Populations absent from a sample were assigned a frequency of zero. Sample-level cell population frequencies were mean-centered and scaled to unit variance, and principal component analysis was performed across all eligible primary and metastatic samples to establish a shared representation of the TME. Scores for the first seven principal components were retained for subsequent analysis.

For participants with both primary and metastatic samples, PCA scores were averaged across samples within each disease state, giving each sample equal weight. Participant specific TME trajectories were defined as displacement vectors connecting the mean primary and metastatic disease positions in PCA space, calculated by subtracting the mean primary disease PCA scores from the corresponding paired mean metastatic disease PCA scores. Trajectory magnitude was calculated as the Euclidean norm of the displacement vector within the principal component subspace under consideration.

To identify recurrent directions of TME remodeling independently of trajectory magnitude, we calculated pairwise cosine dissimilarities between participant specific displacement vectors. Cosine dissimilarity was defined as one minus the normalized dot product of two displacement vectors, such that values of zero, one, and two correspond to concordant, orthogonal, and opposing directions of TME remodeling, respectively. We applied partitioning around medoids (PAM) to the resulting cosine dissimilarity matrix to cluster participants based on trajectory direction. We evaluated two through six clusters, subject to cohort size, and selected the number with the highest average silhouette width. Trajectory clusters were described by the principal component with the largest absolute mean displacement and the direction of that displacement.

We then assessed whether TME trajectory groups were associated with tumor evolution. Metaprogram scores, copy-number scores, and a chemotherapy-resistance score were averaged within each sample and then across samples for each participant and disease state. For each measure, we calculated the metastatic minus the primary disease and summarized distributions by trajectory clusters. Changes in features across trajectories were assessed by comparisons to the grand mean.

