## Supplemental Figures for "Longitudinal scRNAseq-derived tumor and immune cell state alterations define Ewing sarcoma heterogeneity"

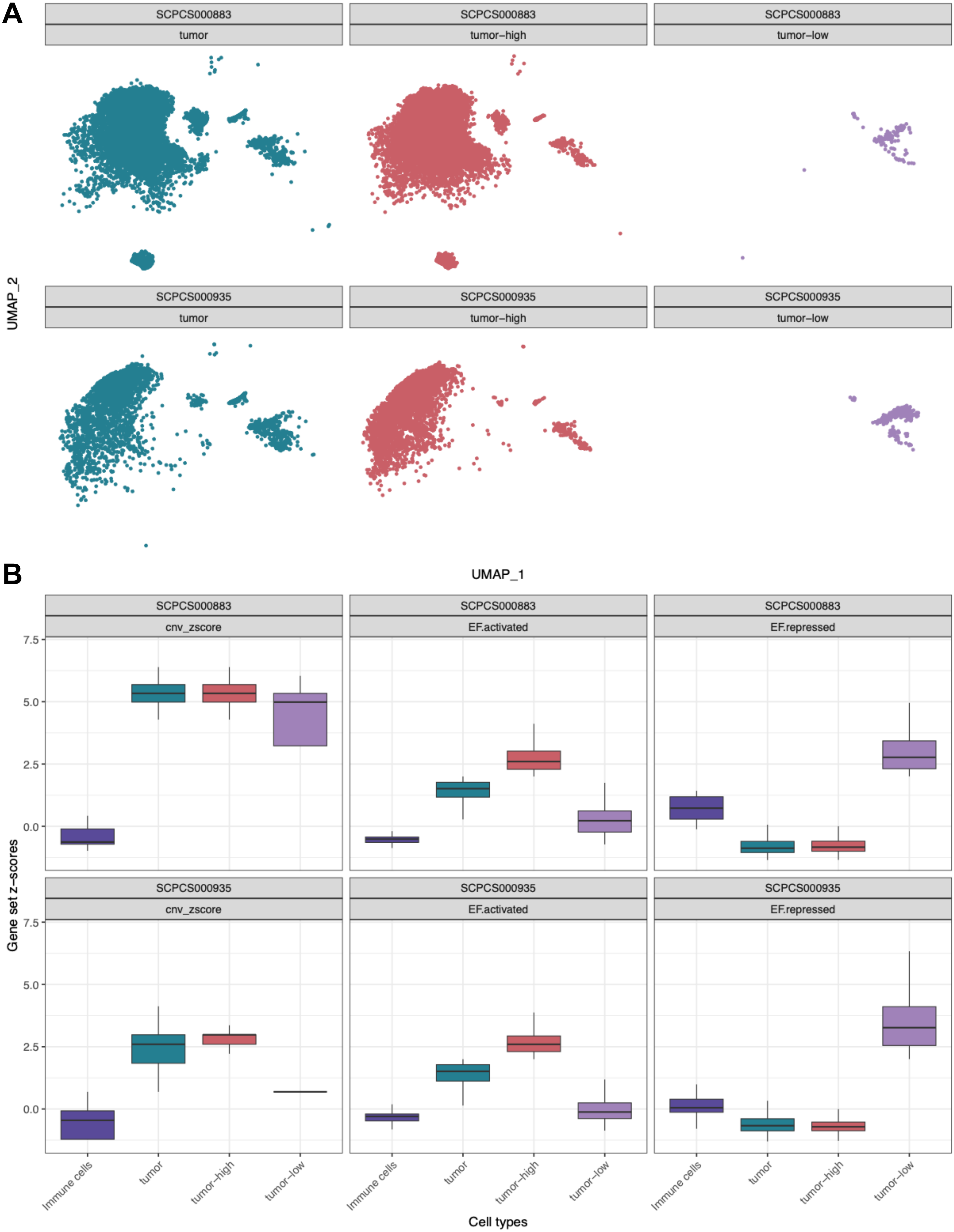

A
UMAP_2
SCPCS000883
tumor
SCPCS000883
tumor-high
SCPCS000883
tumor-low
SCPCS000935
tumor
SCPCS000935
tumor-high
SCPCS000935
tumor-low
UMAP_1
B
Gene set z-scores
SCPCS000883
cnv_zscore
SCPCS000883
EF.activated
SCPCS000883
EF.repressed
7.5
5.0
2.5
0.0
SCPCS000935
cnv_zscore
SCPCS000935
EF.activated
SCPCS000935
EF.repressed
7.5
5.0
2.5
0.0
Immune cells
tumor
tumor-high
tumor-low
Immune cells
tumor
tumor-high
tumor-low
Immune cells
tumor
tumor-high
tumor-low
Cell types

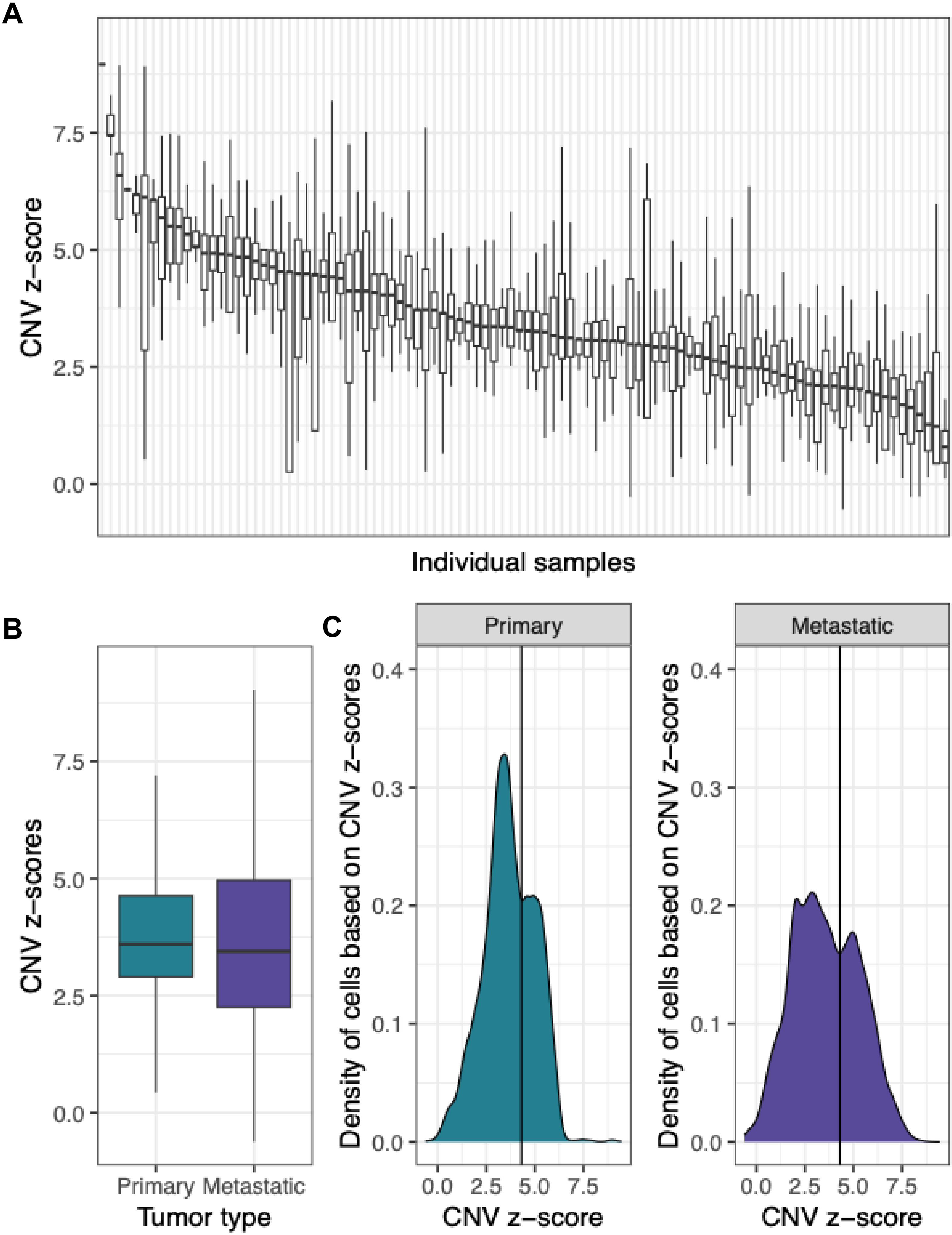

A
CNV z−score
7.5
5.0
2.5
0.0
Individual samples
B
CNV z−scores
7.5
5.0
2.5
0.0
Primary
Metastatic
Tumor type
C
Primary
Density of cells based on CNV z−scores
0.4
0.3
0.2
0.1
0.0
0.0 2.5 5.0 7.5
CNV z−score
Metastatic
Density of cells based on CNV z−scores
0.4
0.3
0.2
0.1
0.0
0.0 2.5 5.0 7.5
CNV z−score

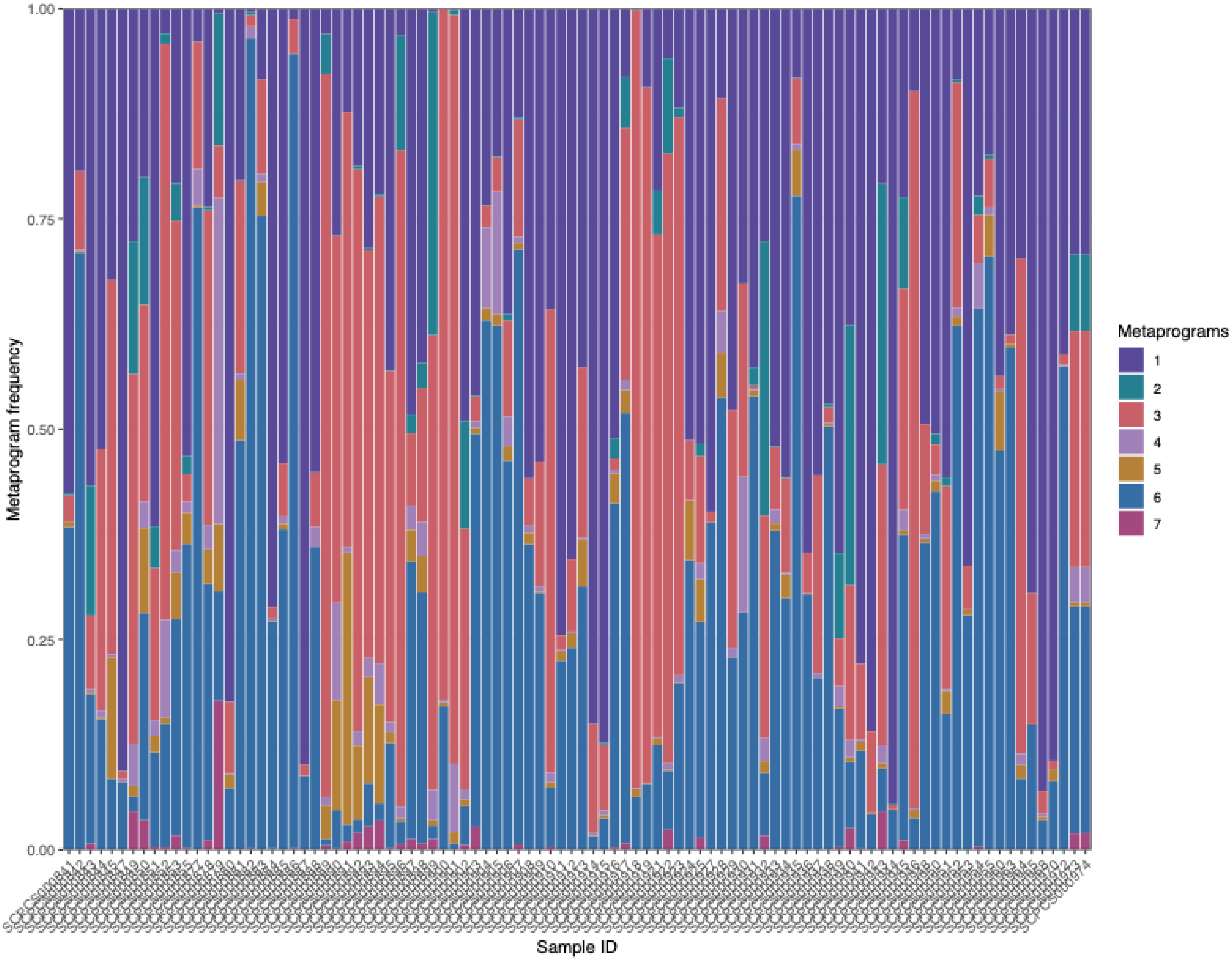

Metaprogram frequency
1.00
0.75
0.50
0.25
0.00
Sample ID
Metaprograms
1
2
3
4
5
6
7

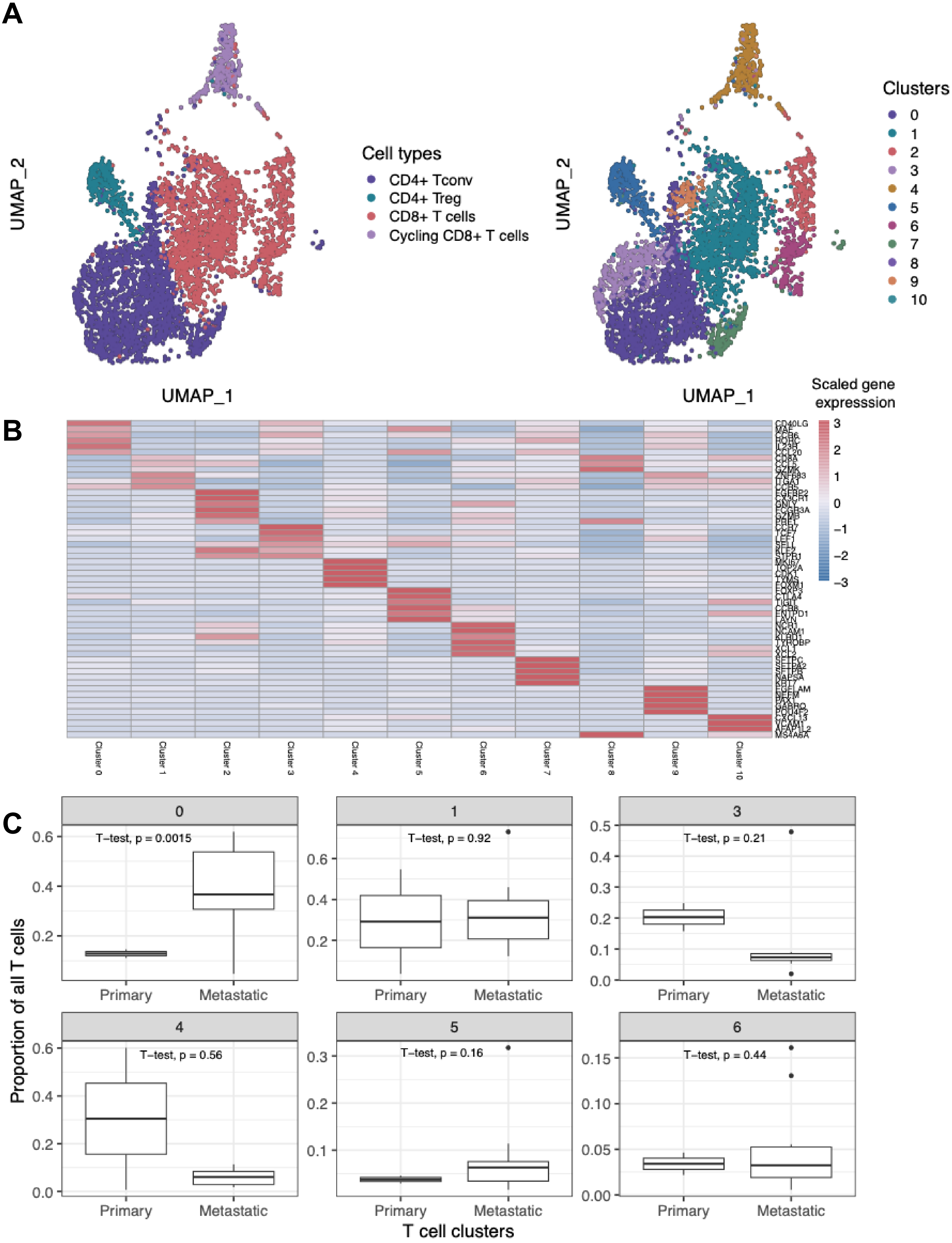

A
UMAP_2
UMAP_1
Cell types
CD4+ Tconv
CD4+ Treg
CD8+ T cells
Cycling CD8+ T cells
UMAP_2
UMAP_1
Clusters
0
1
2
3
4
5
6
7
8
9
10
B
Scaled gene expresssion
3
2
1
0
−1
−2
−3
CD40LG
MAF
CCR6
RORC
IL23R
CCL20
CD8A
CCL5
GZMK
ZNF683
ITGA1
CCR5
FGFBP2
CX3CR1
GNLY
FCGR3A
GZMB
PRF1
CCR7
TCF7
LEF1
SELL
KLF2
S1PR1
MKI67
TOP2A
CDK1
TYMS
FOXM1
FOXP3
CTLA4
TIGIT
CCR8
ENTPD1
LAYN
NCR1
NCAM1
KLRD1
TYROBP
XCL1
XCL2
SFTPC
SFTPA2
SFTPB
NAPSA
KRT7
EGFLAM
NEFM
PAX1
GABRQ
POU4F2
CXCL13
VCAM1
AFAP1L2
MS4A6A
Cluster 0
Cluster 1
Cluster 2
Cluster 3
Cluster 4
Cluster 5
Cluster 6
Cluster 7
Cluster 8
Cluster 9
Cluster 10
C
Proportion of all T cells
T cell clusters
0
T−test, p = 0.0015
0.6
0.4
0.2
Primary
Metastatic
1
T−test, p = 0.92
0.6
0.4
0.2
Primary
Metastatic
3
T−test, p = 0.21
0.5
0.4
0.3
0.2
0.1
0.0
Primary
Metastatic
4
T−test, p = 0.56
0.6
0.4
0.2
0.0
Primary
Metastatic
5
T−test, p = 0.16
0.3
0.2
0.1
Primary
Metastatic
6
T−test, p = 0.44
0.15
0.10
0.05
0.00
Primary
Metastatic

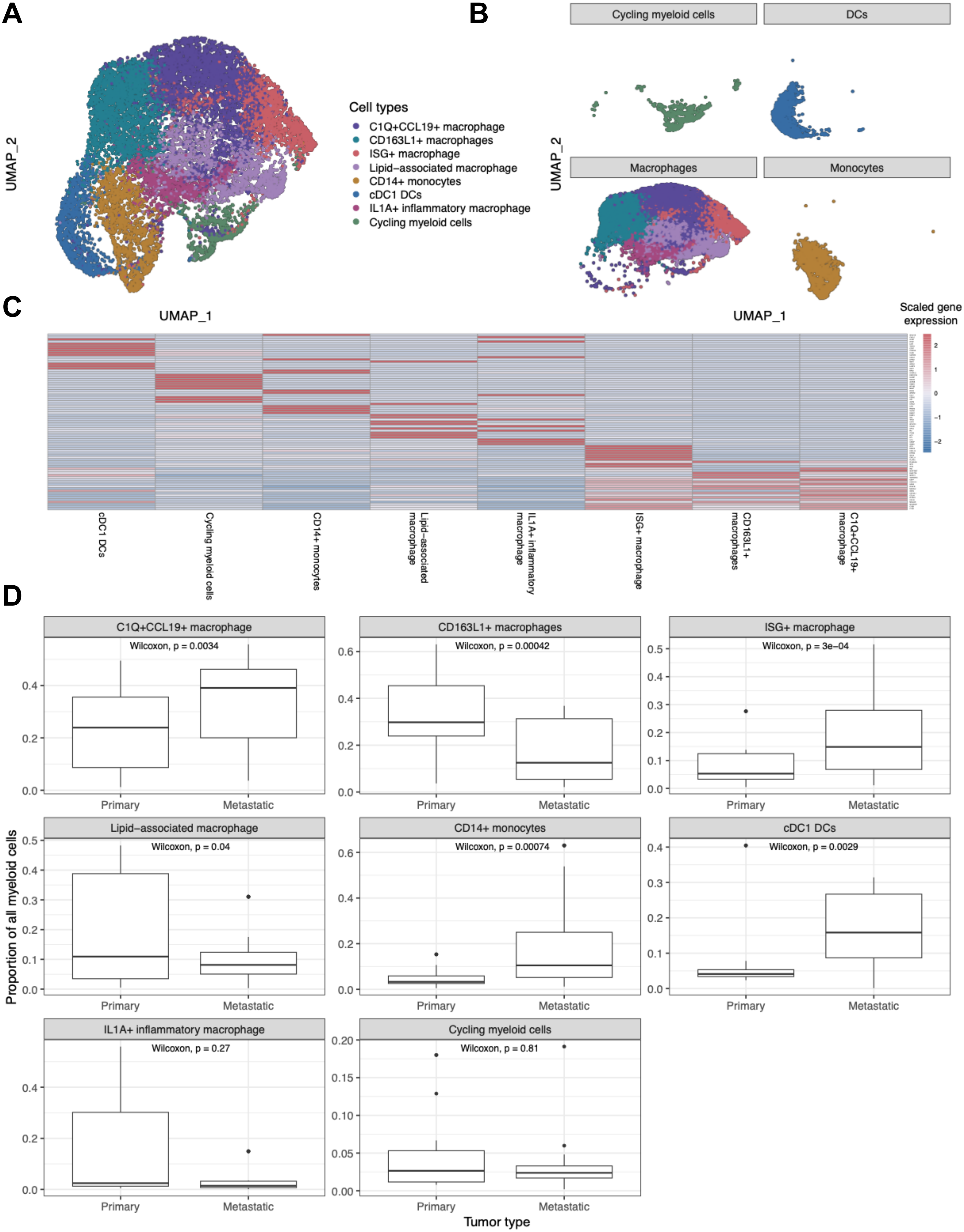

A
UMAP_2
UMAP_1
Cell types
C1Q+CCL19+ macrophage
CD163L1+ macrophages
ISG+ macrophage
Lipid−associated macrophage
CD14+ monocytes
cDC1 DCs
IL1A+ inflammatory macrophage
Cycling myeloid cells
B
Cycling myeloid cells
DCs
Macrophages
Monocytes
UMAP_2
UMAP_1
C
Scaled gene expression
2
1
0
−1
−2
cDC1 DCs
Cycling myeloid cells
CD14+ monocytes
Lipid−associated macrophage
IL1A+ inflammatory macrophage
ISG+ macrophage
CD163L1+ macrophages
C1Q+CCL19+ macrophage
D
Proportion of all myeloid cells
C1Q+CCL19+ macrophage
Wilcoxon, p = 0.0034
0.4
0.2
0.0
Primary
Metastatic
CD163L1+ macrophages
Wilcoxon, p = 0.00042
0.6
0.4
0.2
0.0
Primary
Metastatic
ISG+ macrophage
Wilcoxon, p = 3e−04
0.5
0.4
0.3
0.2
0.1
0.0
Primary
Metastatic
Lipid−associated macrophage
Wilcoxon, p = 0.04
0.5
0.4
0.3
0.2
0.1
0.0
Primary
Metastatic
CD14+ monocytes
Wilcoxon, p = 0.00074
0.6
0.4
0.2
0.0
Primary
Metastatic
cDC1 DCs
Wilcoxon, p = 0.0029
0.4
0.3
0.2
0.1
0.0
Primary
Metastatic
IL1A+ inflammatory macrophage
Wilcoxon, p = 0.27
0.4
0.2
0.0
Primary
Metastatic
Cycling myeloid cells
Wilcoxon, p = 0.81
0.20
0.15
0.10
0.05
0.00
Primary
Metastatic
Tumor type

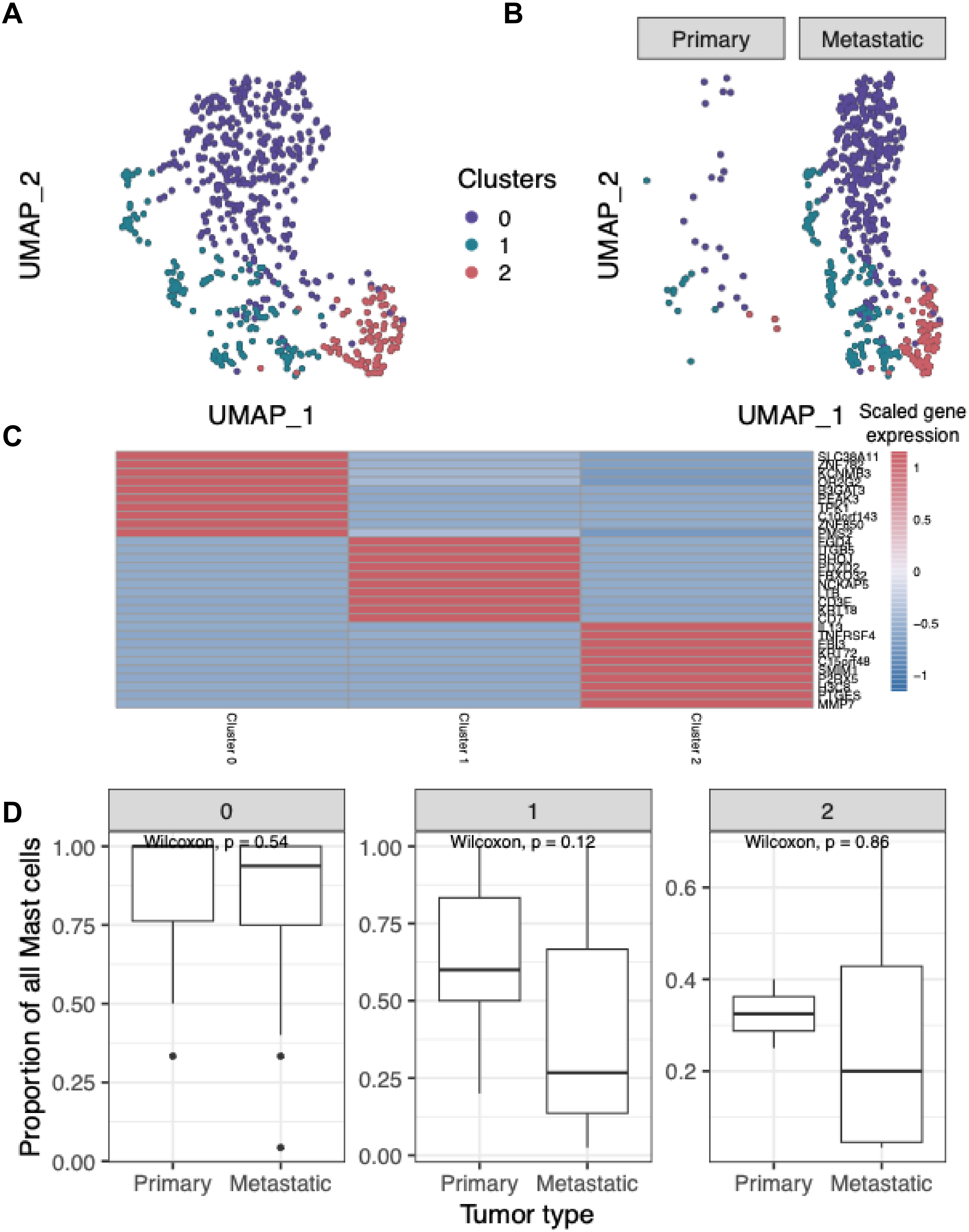

A
UMAP_2
UMAP_1
Clusters
0
1
2
B
Primary
Metastatic
UMAP_2
UMAP_1
C
Scaled gene expression
1
0.5
0
−0.5
−1
SLC38A11
KCNMB3
OR2G2
B3GAT3
PEAK3
TPK1
C10orf143
ZNF850
PMS2
FGD4
ITGB5
RHOJ
PDZD2
FBXO32
NCKAP5
LTB
CD3E
KRT18
CD7
IL13
TNFRSF4
EBI3
KRT72
C15orf48
SMIM1
P2RX5
H3C8
PTGES
MMP7
Cluster 0
Cluster 1
Cluster 2
D
Proportion of all Mast cells
0
Wilcoxon, p = 0.54
1.00
0.75
0.50
0.25
0.00
Primary
Metastatic
1
Wilcoxon, p = 0.12
1.00
0.75
0.50
0.25
0.00
Primary
Metastatic
2
Wilcoxon, p = 0.86
0.6
0.4
0.2
Primary
Metastatic
Tumor type

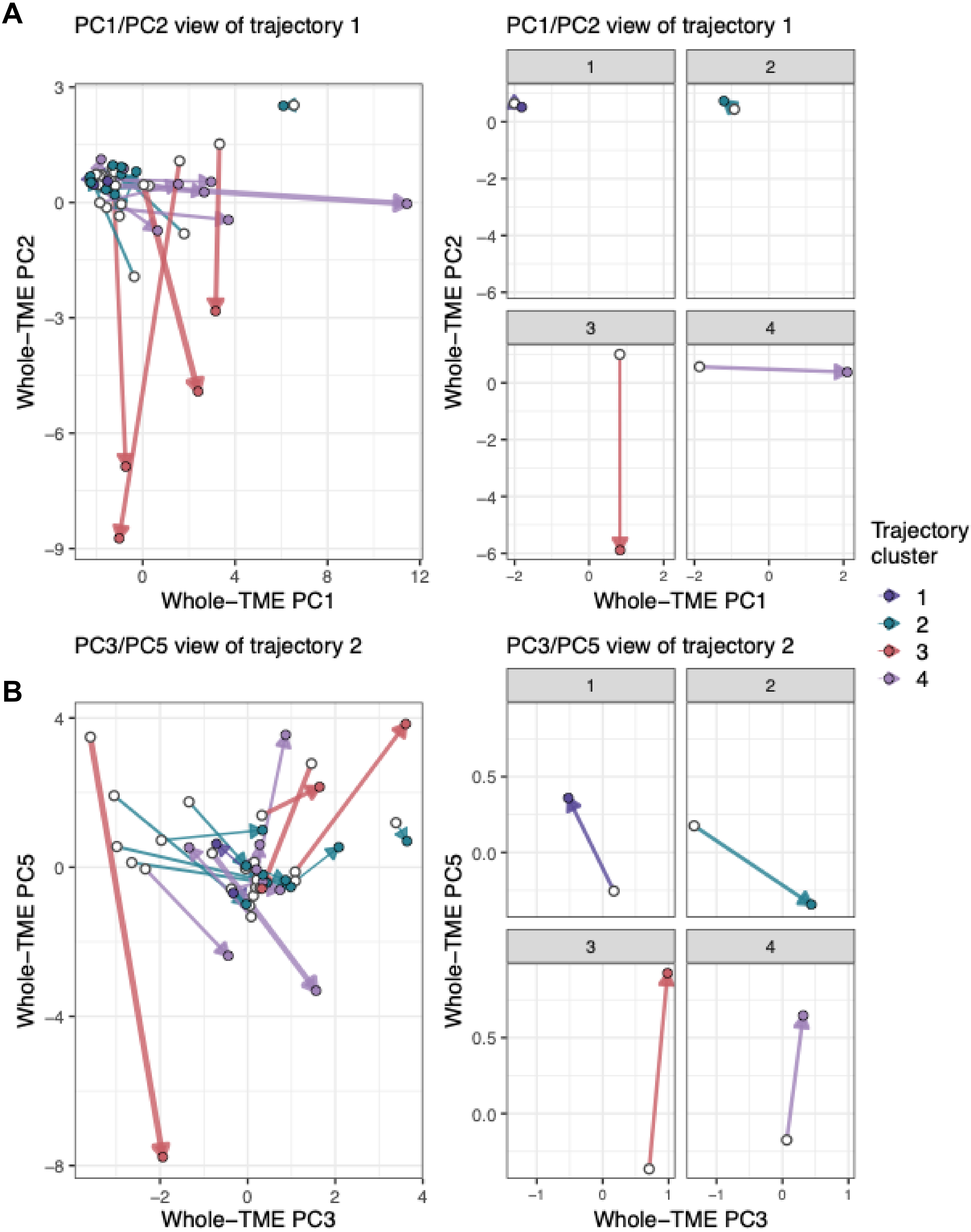

A
PC1/PC2 view of trajectory 1
Whole−TME PC2
3
0
−3
−6
−9
0
4
8
12
Whole−TME PC1
PC1/PC2 view of trajectory 1
1
2
3
4
Whole−TME PC2
0
−2
−4
−6
0
−2
−4
−6
−2
0
2
−2
0
2
Whole−TME PC1
Trajectory cluster
1
2
3
4
B
PC3/PC5 view of trajectory 2
Whole−TME PC5
4
0
−4
−8
−2
0
2
4
Whole−TME PC3
PC3/PC5 view of trajectory 2
1
2
3
4
Whole−TME PC5
0.5
0.0
0.5
0.0
−1
0
1
−1
0
1
Whole−TME PC3

### Supplemental Figure Legends

**Figure S1. Representative outputs from EWS-NF workflow to identify tumor cell subsets.** A) UMAPs showing the tumor, tumor-high, and tumor-low populations from two patients. B) CNV scores, Ewing activated (EF.activated) and Ewing repressed (EF.repressed) gene signatures across normal cells (immune populations) and the tumor, tumor-high, and tumor-low populations from two patients.

**Figure S2. Analysis of CNV status across tumor populations.** A) Distribution of CNV z-scores across all tumor cells from individuals in the study. B) Across patients, no significant change in CNV z-scores was observed between primary and metastatic disease. C) Between primary and metastatic disease, there is a bifurcation in CNV z-scores. The distribution is skewed towards the lower peak of CNV z-scores in primary disease, while a more even distribution between CNV z-score low and CNV z-score high peaks is observed in metastatic disease although this shift is not statistically significant.

**Figure S3. Visualization of metaprogram frequences across tumor cells from all patients.** One metaprogram was identified per cell based upon the highest enrichment score across the 7 metaprograms. The fraction of cells that expressed each metaprogram was then calculated per sample. The most common metaprograms were MP01 (average of 39% of tumor cells per sample), MP06 (average of 28% of tumor cells per sample), and MP03 (average of 24% of cells per sample).

**Figure S4. Distributions of T cell subsets in primary and metastatic disease reveals a higher proportion of Th17-like cells in metastatic disease.** A) UMAPs showing the isolated and refined T cell subsets (left panel) and the clusters that constitute the T cell subsets (right panel). B) Differentially expressed genes across all the T cell clusters. C) A subset of CD4+ T cells (cluster 0) is significantly more frequency in metastatic versus primary disease. This subset exhibited features of Th17 cells, including *CCR6*, *RORC*, and *IL23R*.

**Figure S5. Several myeloid cell subsets as a proportion of all myeloid cells differ between primary versus metastatic disease.** A) UMAP showing the isolated myeloid subsets. B) UMAPs faceted by the major myeloid subsets. C) Differentially expressed genes across all myeloid cell subsets. D) CD163L1+ macrophages and lipid-associated macrophages are more frequency as a proportion of all myeloid cells in primary disease.
C1QC+CCL19+ macrophages, ISG+ macrophages, CD14+ monocytes, and cDC1 DCs are a higher proportion of all myeloid cells in metastatic disease.

**Figure S6. Analysis of mast cells subsets in the TME of Ewing sarcoma.** A) UMAP showing three clusters of mast cells across all samples. B) Mast cells are much more frequency in metastatic versus primary tumors. C) Differentially expressed genes across the three mast cell clusters. Cluster 0 and cluster 2 represent different canonical mast cell states, with cluster 0 showing evidence of signaling responsive mast cells with markers such as *RHEX* and *IL18R1* and cluster 2 showing *IL5* and *IL13* expression. D) Mast cell clusters as a proportion of all mast cells are not significantly different between primary and metastatic disease.

**Figure S7. Visualization of the two additional primary to metastatic trajectories.** A) Two-dimensional view of trajectory 1 from primary to metastatic disease across all individual patients (left panel) and the average trajectory across all patients for trajectory 1 (right panel). B) Two-dimensional view of trajectory 2 from primary to metastatic disease across all individual patients (left panel) and the average trajectory across all patients for trajectory 2 (right panel).
